# Anatomical wiring and cognitive learning make distinct contributions to human cortical organisation

**DOI:** 10.64898/2026.12.14.773818

**Authors:** Xiaobo Liu, Sanwang Wang, Xihan Zhang, Li Dong, Shiang Hu, Ruifang Cui, Xianwei Guo, Tengteng Fan

**Affiliations:** McConnell Brain Imaging Centre, Montreal Neurological Institute, McGill University, Montreal, Canada; Peking University Sixth Hospital, Peking University Institute of Mental Health, NHC Key Laboratory of Mental Health (Peking University), National Clinical Research Center for Mental Disorders (Peking University Sixth Hospital), Beijing, China; Department of Psychology, Yale University, New Haven, CT, USA; The Clinical Hospital of Chengdu Brain Science Institute, MOE Key Lab for Neuroinformation, School of Life Science and Technology, University of Electronic Science and Technology of China, Chengdu, China; Key Laboratory of Intelligent Computing and Signal Processing of Ministry of Education, School of Computer Science and Technology, Anhui University, Hefei 230601, China; School of Artificial Intelligence, Huzhou Normal University, Huzhou, Zhejiang, China; The School of Computer and Data Science, Minjiang University, Fuzhou 350108, China

**Keywords:** Cortical modularity, Recurrent neural networks, Anatomical wiring constraints, Functional specialisation, Cognitive learning, Structural connectivity, Brain network organisation, Individual variability

## Abstract

The human cortex supports diverse cognitive functions through specialised yet interconnected systems. Whether this organisation arises from anatomical wiring constraints or develops through cognitive learning remains unclear. Here we used recurrent networks mapped onto 200 cortical regions to separate these contributions from the spatial organisation of information pathways. Stronger wiring penalties increased modularity more consistently than increasing task diversity, and cost-only controls reproduced or exceeded trained modularity at matched sparsity. Anatomically placed inputs and outputs promoted alignment with cortical systems, which was markedly reduced by random placement. Functional clusters reflected information pathways before training; their alignment with these pathways weakened as structural modules became organised around them, and the two organisations remained weakly aligned throughout training. In models informed by the connectomes of 573 adults, learning preserved individual anatomical differences but did not recover individual-specific resting-state functional connectivity. Age-related differences in modelled system segregation were statistically accounted for by anatomical organisation. These findings indicate that cortical-like organisation in task-trained models reflects anatomical constraints and information pathways as well as learning, distinguishing the origins of modular wiring from those of functional differentiation.

## Introduction

The human cortex supports diverse cognitive functions through specialised yet interconnected systems^1,3,3,4^. This organisation allows different cortical regions to support distinct operations while coordinating information across systems. Yet whether this organisation arises from anatomical wiring constraints or develops through cognitive learning remains unclear. Wiring-economy accounts emphasise the physical costs of neuronal connections^1^, whereas computational accounts propose that distinct cognitive demands favour specialised circuits. Task-trained recurrent neural networks (RNNs) provide a means of testing these explanations under controlled conditions^5^. Wu et al. showed that multitask learning promotes modular organisation particularly under capacity constraints, with incremental learning yielding especially modular networks^6^. Spatially embedded RNNs can also develop brain-like organisation when long connections are costly^7^. Together, these observations raise the question of how much of cortical organisation can be attributed to anatomical constraints, and how much emerges through cognitive learning.

Answering this question requires distinguishing the organisation encoded in anatomical connectivity from the organisation established through learning. It also requires separating the architecture of connections from the functional differentiation expressed during information processing. Structural pathways constrain neural interactions, but functional coupling also depends on indirect interactions and regional dynamics^8,9,10^. Cortical geometry provides an additional constraint on macroscale activity^11^, and cognitive operations engage distributed systems rather than interchangeable cortical regions^3,4^. Two common model assumptions can obscure these distinctions: a fixed anatomical mask supplies much of the connection topology in advance, whereas unrestricted input and output connections reduce the need for information to traverse the recurrent graph. A graded wiring penalty permits connections to adapt without imposing a fixed topology. Comparing anatomically placed, global and randomly placed information pathways, and tracking activity and connectivity before and during learning, can then test whether brain-like organisation reflects anatomical constraints, the distribution of information pathways or changes acquired through learning.

If anatomical wiring and cognitive learning contribute differently to cortical organisation, their relative contributions should also matter for individual differences and ageing. Structural and functional organisation vary across adulthood^12,13,14^, and resting-state functional connectivity contains identifiable individual information^15^. Yet recovering individual-specific functional connectivity from structural connectivity remains difficult when evaluated against appropriate group-level benchmarks^16,17^. If task learning on individual anatomy captures functional individuality, learned network properties should preferentially correspond to the same person’s functional data. If learning adds to age-related anatomical differences in system organisation, the age associations in trained networks should extend beyond those in the anatomical prior itself. These predictions provide complementary tests of the explanatory scope of connectome-informed task models.

Here we asked to what extent the organisation of cortical systems reflects anatomical wiring constraints or emerges through cognitive learning. We constructed RNNs mapped onto 200 cortical regions with four graded wiring costs (uniform, distance, structural connectome and a length-matched surrogate), and compared one task with 20 interleaved cognitive tasks. We examined the spatial organisation of connections and activity, then used a sparsity-matched cost-only control, randomised input–output placement and training trajectories to distinguish structural constraints from information pathways and learning. Finally, we used structural connectomes of 573 Cam-CAN adults^18,19^ to evaluate individual functional specificity, the anatomical specificity of a task-derived wiring rule^6^ and age-related differences in modelled system organisation. By testing what is already supplied by anatomical constraints and information pathways, what changes during learning and what generalises to individual human connectomes, we sought to distinguish the origins of cortical-like organisation within these models.

## Results

### Separating anatomical wiring constraints from cognitive learning

To determine whether cortical-like organisation reflects anatomical constraints or cognitive learning, we first varied wiring penalties and task diversity while controlling the location of information pathways. Each network had 200 recurrent units, one per Schaefer cortical parcel^20^, and a dense recurrent matrix in which every connection was allowed (Fig. 1). Training minimised the task error plus λΣ|*W*_ij_|*C*_ij_, where the cost matrix C encodes what a connection costs (Fig. 2a). A uniform cost penalises all connections equally (an L1 penalty). A distance cost makes long connections expensive. The SC prior makes pairs with strong group-average streamline connectivity cheap and pairs without streamlines expensive. The SC length null is the same prior built from a surrogate connectome in which streamline strengths were exchanged among pairs of similar length; it reproduces how cost rises with distance (Fig. 2b) but not which pairs are cheap. All costs were scaled to the same mean, so λ sets the size of a wiring budget that each cost spends differently. The cheapest 10% of pairs under the SC prior fell within one Yeo network^21^ more often (34%) than under the distance cost (31%) or the length null (27%), against 16% of all pairs (Fig. 2c).

**Fig. 1:**
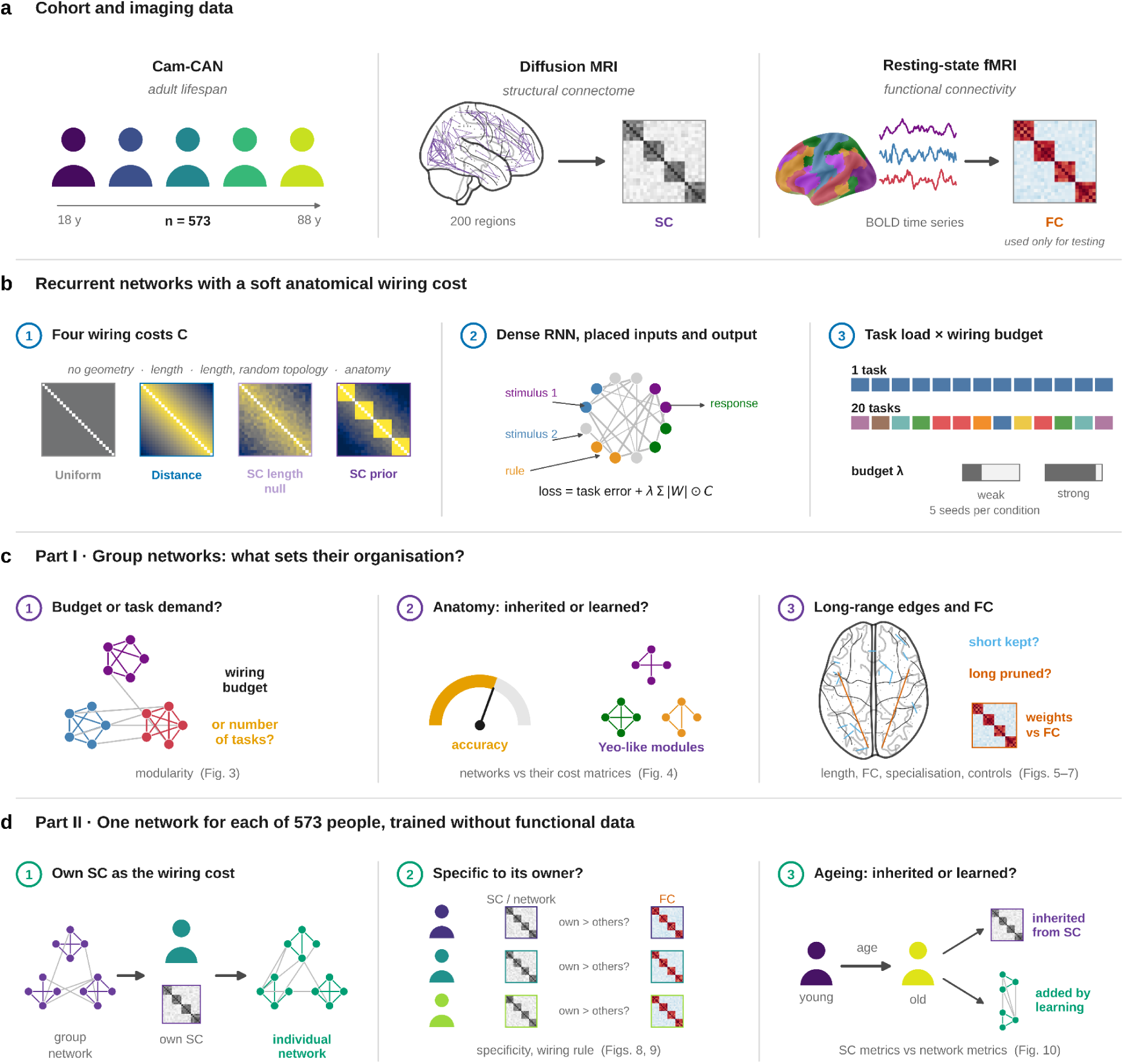
Study design. **a**, Cohort and imaging data: 573 Cam-CAN adults aged 18–88 years; diffusion MRI gives each participant’s structural connectome (SC) and resting-state fMRI their functional connectivity (FC) over 200 cortical regions. FC is used only to test the networks, never to train them. **b**, Recurrent networks with a soft anatomical wiring cost: (1) four cost matrices C — uniform (no geometry), Euclidean distance (length), the SC length null (length profile of SC with random topology) and the SC prior (anatomy); (2) a dense 200-unit RNN, one unit per region, whose stimulus, rule and response connections are restricted to specific cortical systems, trained with loss = task error + λΣ|W| ⊙ C; (3) one task or 20 interleaved tasks, at a weaker and a stronger wiring budget λ, five seeds per condition. **c**, Part I asks whether budget or task load sets modularity, whether the organisation that anatomy brings is inherited from the cost or learned (Fig. 4) and how short and long connections are used, and whether weights resemble FC, how units specialise for tasks (Fig. 6), and, with three controls, whether these effects survive removing the task, randomising input placement and tracking training. **d**, Part II fine-tunes the group network with each participant’s own SC as the cost (all 573 participants), asks whether these networks are specific to their owner, tests whether a task-derived wiring rule reproduces each participant’s connectome and splits age effects into those inherited from the participant’s SC and those that arise in learning. Brain renderings show group data drawn with Nilearn: in **a**, the 160 strongest group-SC connections on a glass brain (sagittal view) and the Yeo-7 networks on the inflated left hemisphere; in **c**, examples of strong group-SC connections shorter than 25 mm (blue) and longer than 100 mm (orange). Other elements are schematic.

**Fig. 2:**
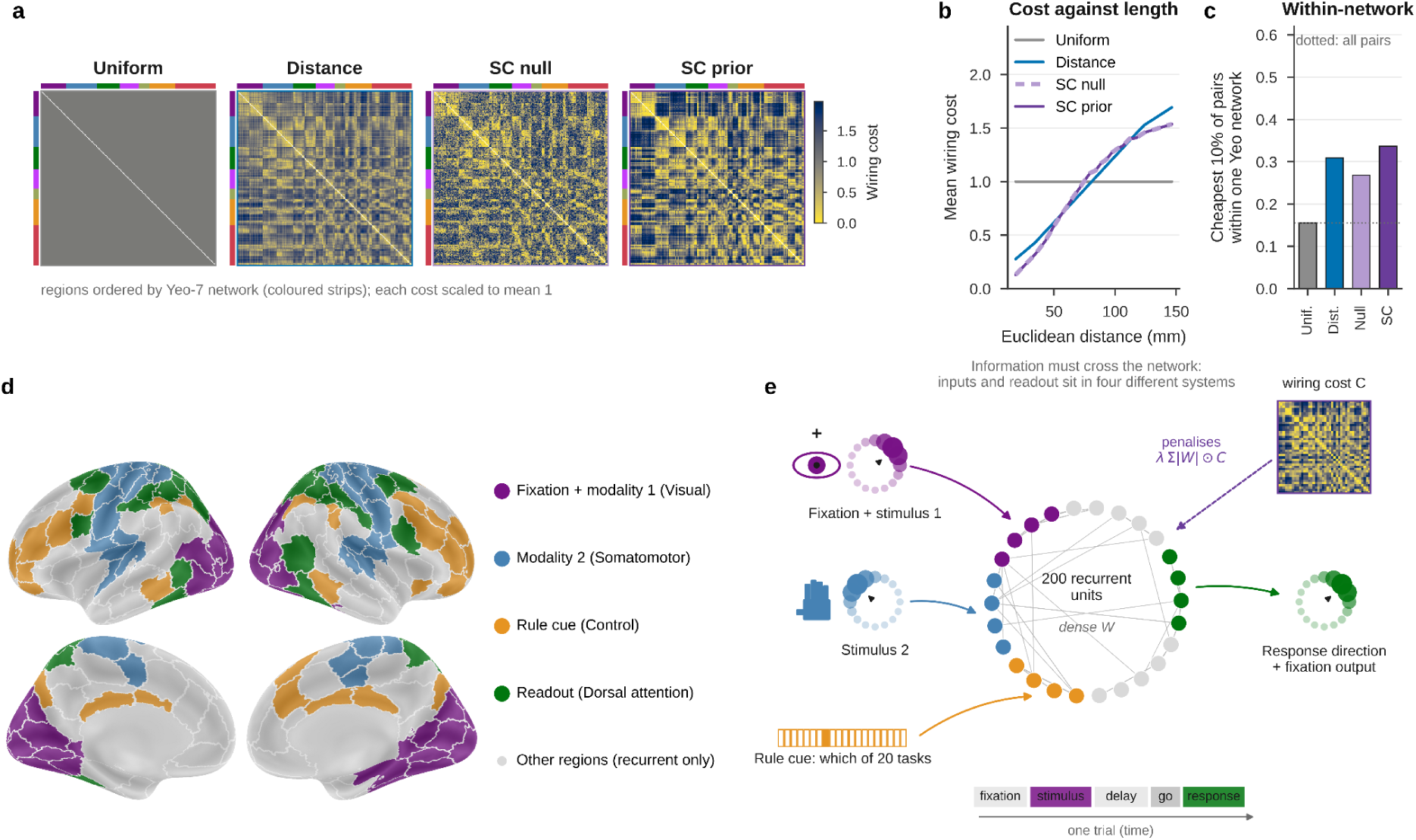
Soft wiring costs and anatomically placed inputs and outputs. **a**, The four cost matrices, with regions ordered by Yeo-7 network (coloured strips); each cost is scaled to a mean of 1 over off-diagonal pairs, so that λ sets the same total budget for all costs. Uniform, every connection costs the same (an L1 penalty); distance, Euclidean distance between parcel centroids; SC prior, 1 − rank of group SC strength, with pairs without streamlines costing the most; SC null, the same transform applied to a surrogate SC in which strengths were permuted among pairs of similar length. **b**, Mean cost as a function of Euclidean distance (20 bins of equal pair count). The SC null reproduces the distance dependence of the SC prior by construction. **c**, Fraction of the cheapest 10% of pairs that lie within one Yeo network; dotted line, fraction of all pairs (16%). **d**, Regions receiving inputs or sending the readout, shown on the inflated cortical surface (left and right hemispheres, lateral and medial views): fixation and stimulus modality 1 enter visual units, modality 2 somatomotor units and rule cues frontoparietal control units; the response is read out from dorsal-attention units. Grey, ventral attention, limbic and default regions, which have recurrent connections only. **e**, Information flow in one trial. Stimuli are population codes on a ring of input units (bump of activity at the stimulus direction; eye, modality 1 with the fixation cue; hand, modality 2), and the rule cue is a one-hot vector indicating which of the 20 tasks is to be performed. Each input projects only to the units of its cortical system (coloured units on the ring of 200 recurrent units), and the response direction and fixation output are read only from dorsal-attention units, so stimulus information must cross the dense recurrent matrix W, whose weights are penalised by λΣ|W|⊙C. Bottom, the epochs of a trial (fixation, stimulus, delay, go cue, response); epochs vary across tasks.

Inputs and outputs were restricted to the cortical systems that would receive and send them: stimuli and fixation entered visual and somatomotor units, rule cues entered frontoparietal control units, and responses were read out from dorsal-attention units (Fig. 2d,e). Information therefore had to cross the recurrent network to reach the readout, and the remaining networks — ventral attention, limbic and default — received no direct input. Networks were trained for 10,000 steps on one task (dm1) or on all 20 tasks of Yang et al.^5^, at two budgets (λ = 10^−5^ and 3 × 10^−5^), with five seeds per condition that shared initial weights and task stream across costs. Globally connected inputs and outputs, as in the original model^6^, served as a control (three seeds). At the weaker budget, 4 of 20 networks diverged within 500 steps and were excluded; none diverged at λ = 3 × 10^−5^ (Supplementary Fig. 3). Together, these conditions separate the strength and spatial distribution of wiring penalties from task diversity and the location of information pathways.

### Wiring penalties increase modularity more consistently than task diversity

We first asked whether modular organisation was more consistently associated with the strength of wiring constraints or with task diversity. Modularity rose with the wiring budget under every cost (λ = 3 × 10^−5^ versus 10^−5^: ΔQ = 0.019–0.056; paired P = 7 × 10^−5^ to 0.08 with 3–5 seeds; Fig. 3a,c). Training on 20 tasks instead of one raised modularity under the uniform cost (Q = 0.144 versus 0.090, q ≈ 0.048) and, more weakly, under the distance cost (0.125 versus 0.097, q ≈ 0.112), but not under either SC-shaped cost (SC prior 0.124 versus 0.118, q ≈ 0.44; length null 0.112 versus 0.101, q ≈ 0.387; Fig. 3c,e). The task-number contrast was largest under the uniform cost; effects under structured costs were smaller or uncertain. Modularity peaked within the first 1,000–2,000 steps, when the penalty pruned most weights, and then declined slowly as task learning continued (Fig. 3d; Supplementary Fig. 1). Across networks trained on 20 tasks, more modular networks were less accurate (Spearman ρ = −0.63; Fig. 3b), the opposite of the positive association between modularity and performance reported for networks with fixed masks and global inputs and outputs^6^. This association is consistent with a trade-off between wiring regularisation and task performance, but does not establish a causal effect of modularity itself. A cost-only control examined whether task optimisation was necessary to obtain this degree of modularity at matched sparsity (Fig. 7a–d). Applying each cost directly to the same initial weights as a soft threshold, set so that the network was exactly as sparse as its task-trained counterpart, gave the same modularity under the uniform cost (Q = 0.142 versus 0.144 after training) and much higher modularity under the distance, length-null and SC costs (0.28–0.38 versus 0.11–0.13; trained lower in 5 of 5 seeds for each cost). At matched sparsity, task optimisation did not increase modularity above the cost-only baseline. Thus, under the tested conditions, anatomical wiring penalties can account for the extent of structural modularity without requiring task optimisation at matched sparsity; we next examined whether this also explains the spatial organisation of cortical systems.

**Fig. 3:**
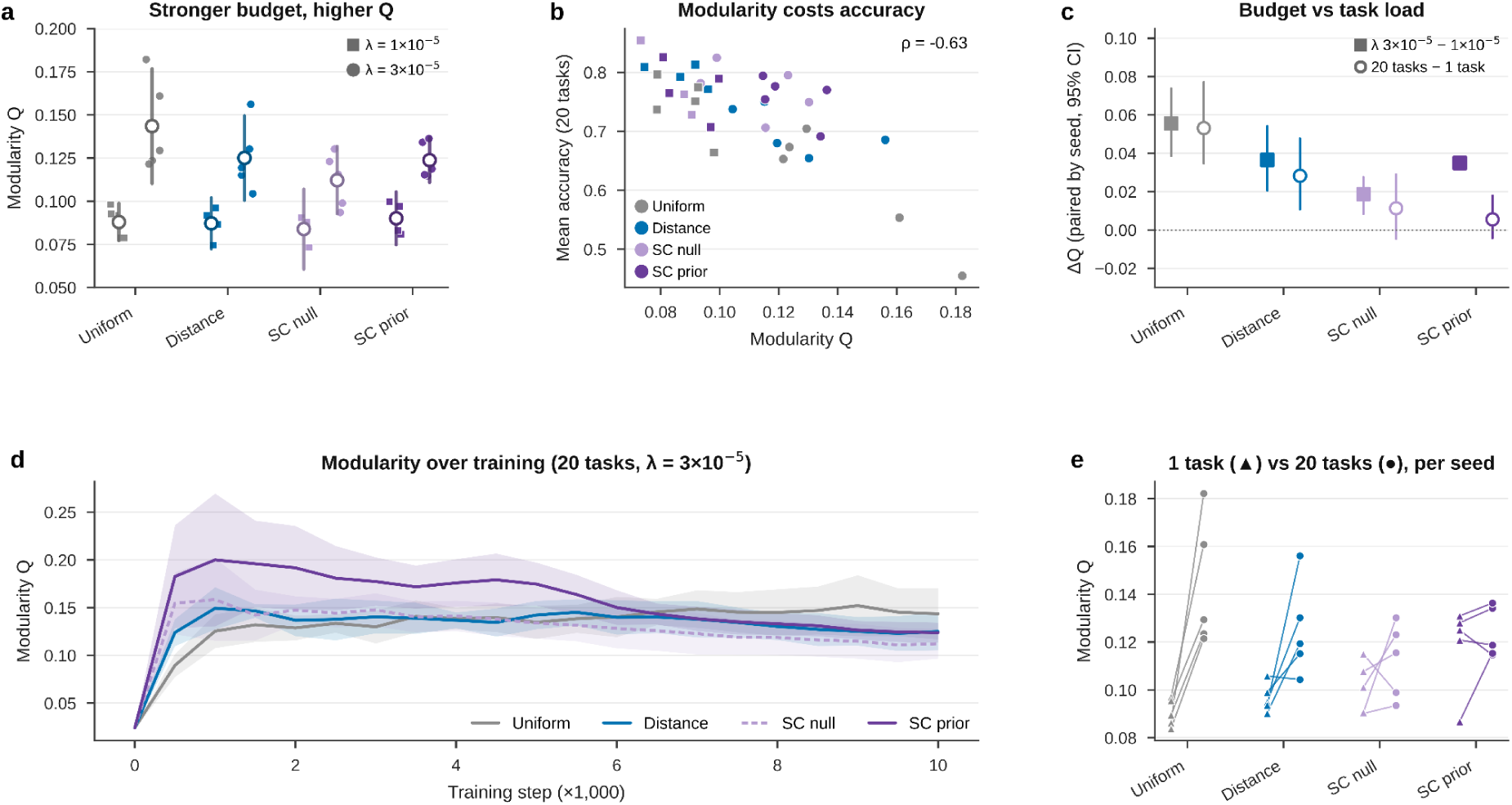
Effects of wiring penalties and task diversity on modularity. Placed inputs and outputs throughout. **a**, Directed modularity Q of |W| after 10,000 steps of 20-task training for each cost at the weaker (λ = 1 × 10^−5^, squares) and stronger (3 × 10^−5^, circles) budget; points, seeds; bars, mean and 95% CI. Four networks at the weaker budget diverged and are not shown (Supplementary Fig. 3). **b**, Mean accuracy over the 20 tasks against Q for all 20-task networks (Spearman ρ = −0.63; sample size to be verified). **c**, Paired change in Q with a stronger budget (filled squares; λ 3 × 10^−5^ − 1 × 10^−5^, 20 tasks) and with more tasks (open circles; 20 tasks − 1 task, λ = 3 × 10^−5^), mean and 95% bootstrap CI over seeds. **d**, Q over training (20 tasks, λ = 3 × 10^−5^; mean ± s.d. over five seeds). **e**, Q of networks trained on one task (dm1, triangles) and on 20 tasks (circles); lines connect networks of the same seed.

### Cortical system alignment reflects information pathways and anatomical priors

We next asked whether the organisation of connections, rather than simply the degree of modularity, corresponded to human cortical systems. Placing inputs and outputs in their cortical systems made the network’s modules align with the Yeo-7 systems: normalised mutual information (NMI) between the modules of the strongest 10% of weights and the Yeo partition was 0.20–0.28 with placed inputs and outputs and 0.06–0.17 with global ones (all P ≤ 0.015; Fig. 4g). Placement also cost accuracy (0.61–0.77 versus 0.83–0.86; Fig. 4h), consistent with the requirement for information to traverse recurrent pathways.

**Fig. 4:**
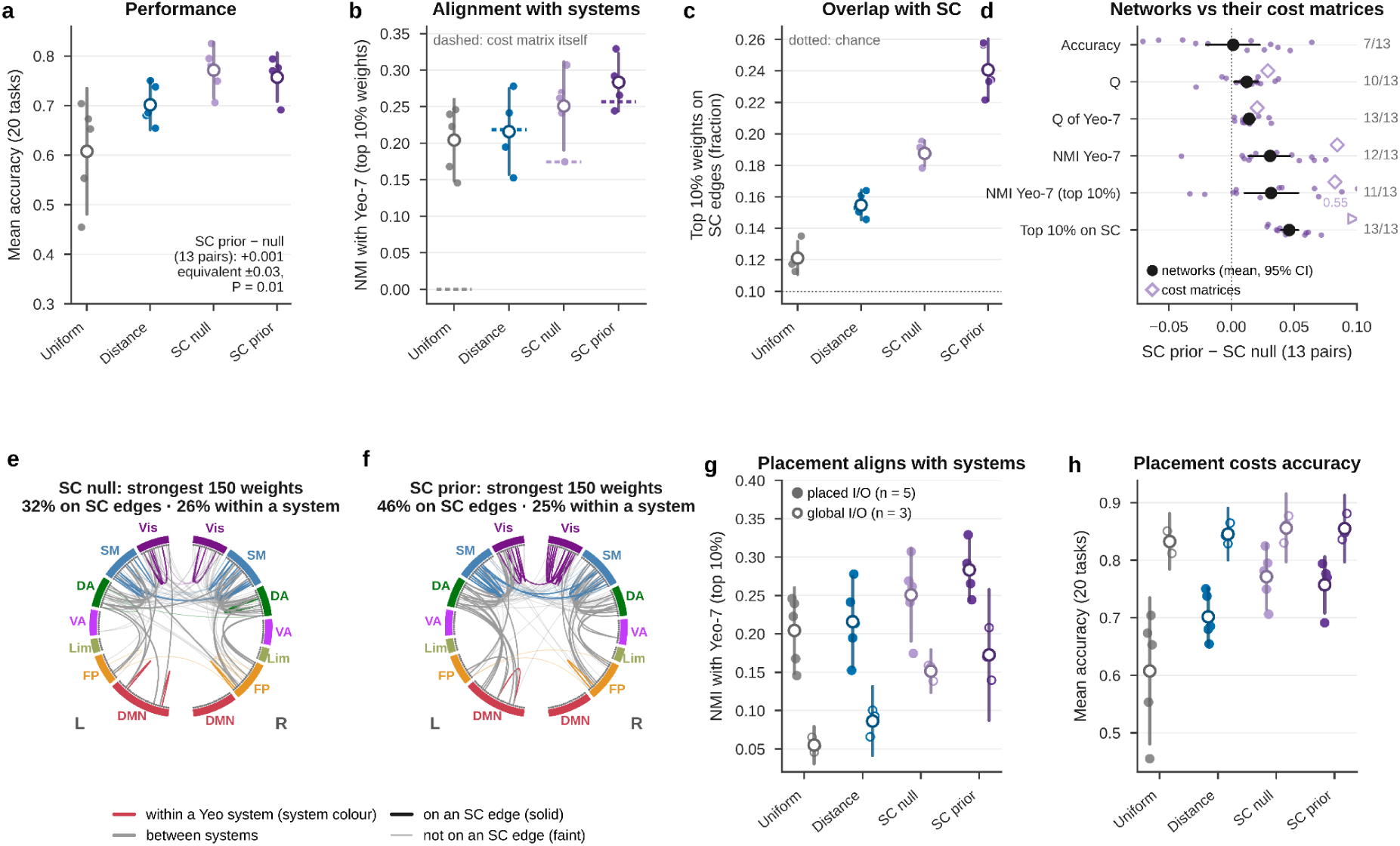
Input placement organises the network; the connectome’s system structure is inherited from the cost. **a**–**c**, Placed inputs and outputs, 20 tasks, λ = 3 × 10^−5^, five seeds: **a**, mean accuracy over 20 tasks; inset, SC prior − SC null pooled over 13 matched pairs (budget × task load × seed) with a two one-sided test of equivalence within ±0.03. **b**, Normalised mutual information (NMI) between the modules of the strongest 10% of weights and the Yeo-7 partition; dashed lines, the same measure computed on each cost matrix itself (prior *P* = 1 − *C*/max *C*). **c**, Fraction of the strongest 10% of weights that lie on the strongest 10% of group-SC pairs; dotted line, chance (0.10). **d**, SC prior − SC null for six measures over the 13 matched pairs (small points); black points and lines, mean and 95% bootstrap CI; numbers at right, pairs in which the SC prior was higher; open diamonds, the same difference between the two cost matrices themselves (arrow, off scale: 0.55). A smaller network difference indicates attenuation of the contrast between the anatomical priors after training. **e**,**f**, Connectograms of the 150 strongest weights of one seed under the SC null (**e**) and the SC prior (**f**). Regions are arranged on a circle by hemisphere (left, L; right, R) and, within each, by Yeo network (outer ring; Vis, visual; SM, somatomotor; DA, dorsal attention; VA, ventral attention; Lim, limbic; FP, frontoparietal control; DMN, default mode). Edges within a Yeo network take its colour and edges between networks are grey; edges on an SC edge are drawn solid and those not on an SC edge faint. **g**,**h**, NMI with Yeo-7 (top 10% weights; **g**) and mean accuracy (**h**) with placed (filled; n = 5 seeds) and global (open; n = 3) inputs and outputs. Bars, mean and 95% CI.

With placed inputs and outputs, the SC prior made networks more accurate than the uniform cost (0.757 versus 0.608, P = 0.008) and better aligned with Yeo systems (NMI 0.283 versus 0.204, P = 0.004), and concentrated the strongest weights on anatomical connections (24% of the top 10% of weights on the 10% strongest SC pairs, against 12% for the uniform cost, 15% for distance and 10% expected by chance; Fig. 4a–c). To ask what the specific connectome adds beyond its length profile, we compared the SC prior with its length null in every matched condition (13 pairs across budgets, task loads and seeds). Accuracy was equivalent (Δ = +0.001; equivalence within ±0.03, P = 0.015). The SC prior placed more of the strongest weights on SC edges in all 13 pairs (Δ = 0.046, P = 2.8 × 10^−8^), and raised modularity of the Yeo partition (13 of 13 pairs, P = 1.1 × 10^−4^), NMI with Yeo-7 (12 of 13, P = 0.004) and overall modularity (10 of 13, P = 0.033) (Fig. 4d–f). With global inputs and outputs, where placement cannot contribute, the same pattern held (NMI 0.193 versus 0.166; strongest weights on SC edges 0.38 versus 0.25; Supplementary Fig. 4).

Because the SC prior is built from the connectome, part of this advantage could be present in the cost before any learning. We therefore analysed each cost matrix itself (as a prior, *P* = 1 − *C*/max *C*) exactly as we analysed the weights, as we also do for the individual networks below. The SC prior matrix was already better aligned with Yeo networks than the length-null matrix (NMI of the strongest 10% of pairs 0.257 versus 0.174; Q of the Yeo partition 0.038 versus 0.017), and by construction all of its strongest pairs lie on SC edges (45% for the null). For every measure, the difference between trained networks was smaller than the difference between their cost matrices (NMI with Yeo-7, +0.031 versus +0.084, network difference larger in 0 of 13 pairs, P = 4.9 × 10^−5^; strongest 10%, +0.032 versus +0.083, 2 of 13, P = 7.5 × 10^−4^; Q of the Yeo partition, +0.014 versus +0.021, 3 of 13, P = 0.024; strongest weights on SC edges, +0.046 versus +0.55, 0 of 13; Fig. 4b,d). Under the SC prior, the network’s alignment with Yeo systems (0.283) barely exceeded that of its own cost matrix (0.257), whereas under the uniform cost, which carries no structure, a similar alignment (0.204) arose from input placement alone. The additional system alignment associated with the connectome was already encoded in the prior, and its advantage over the length null was attenuated after optimisation; the prior is not the initial weight matrix.

Because inputs were assigned by Yeo network, part of this alignment could be inherited from the input layout. We therefore tested the ventral attention, limbic and default units, which receive no input and send no output. Among these units, the SC prior aligned modules with Yeo networks better than the distance cost (NMI difference 0.048, 13 of 14 pairs, P = 5.9 × 10^−5^) and the uniform cost (0.035, P = 0.004), and concentrated weight within networks more than the uniform cost (within-network share 1.25 times chance versus 1.03, 13 of 14 pairs, P = 5.8 × 10^−4^). The difference from the length null was smaller (NMI +0.015, P = 0.077; within-network share +0.12, P = 0.10) with placed inputs and outputs, and clear with global ones (NMI +0.062, within-network share +0.16, 3 of 3 seeds; Supplementary Fig. 4). Here too the structure was largely present in the cost matrices: among these units, the SC prior matrix was itself better aligned with Yeo networks than the distance (NMI 0.173 versus 0.081) and null matrices (0.083), and the network difference from the null was smaller than the cost-matrix difference in all 13 pairs (+0.015 versus +0.090, P = 7.7 × 10^−7^). Only the within-network share of weight rose more in the networks than in the cost matrices (+0.12 versus +0.075), and not significantly (8 of 13 pairs, P = 0.53). Thus the anatomical prior supplied system-level information without its advantage being amplified by learning; the location of information pathways also contributed to cortical system alignment.

### Anatomical costs preserve local connections but do not reproduce resting activity

To understand how these constraints shaped the connections themselves, we asked which local and long-range weights were retained during training. Training under every cost removed most long-range weight (fraction of initial mean |W| retained on pairs ≥ 96.6 mm: 0.22–0.32 at λ = 3 × 10^−5^, 20 tasks; Fig. 5a,d). The costs differed in what they kept: the uniform cost also removed most short-range weight (retained 0.35), the distance cost kept 0.61, and both SC-shaped costs kept nearly all of it (SC prior 0.89, length null 1.01; short versus long, P ≤ 1.5 × 10^−4^). The share of total weight on long connections fell from 0.33 at initialisation to about 0.15 within 2,000 steps under the distance and SC-shaped costs and recovered slightly as training continued, whereas under the uniform cost it settled at 0.25 (Fig. 5b).

**Fig. 5:**
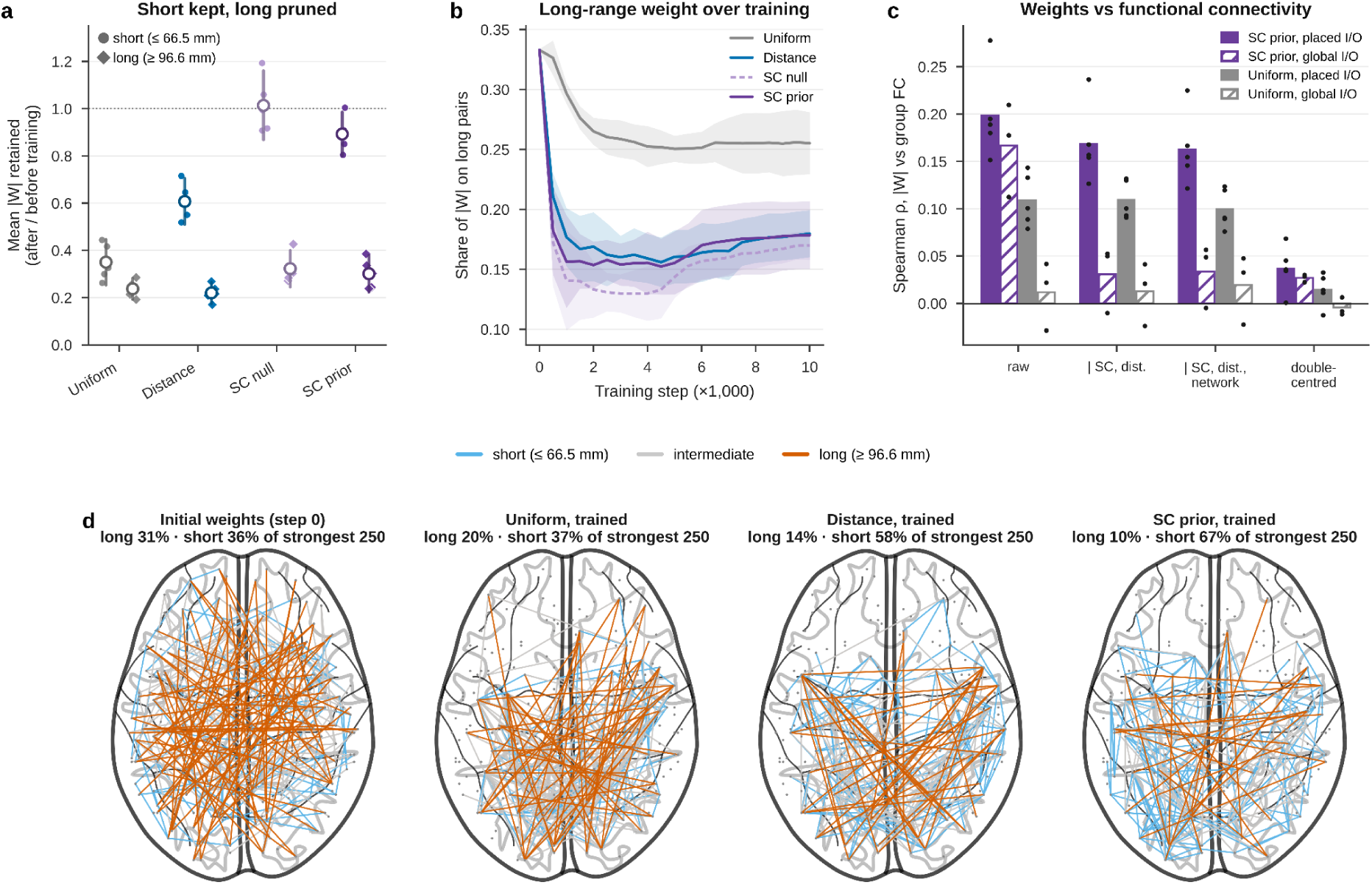
Connectome-shaped costs keep short connections and prune long ones. 20 tasks, λ = 3 × 10^−5^, placed inputs and outputs unless stated. **a**, Mean |W| after training divided by mean |W| at initialisation, for short (≤ 66.5 mm, lower third of distances; circles) and long pairs (≥ 96.6 mm, upper third; diamonds). **b**, Share of total |W| on long pairs over training (mean ± s.d. over five seeds); the value at step 0 is that of the random initial matrix. **c**, Spearman correlation between symmetrised |W| and group-average resting-state FC (raw), then partial correlations controlling for SC strength and distance, additionally for same-network membership, and after double-centring both matrices (which removes node-level effects), for the SC prior and uniform cost with placed (filled) and global (hatched) inputs and outputs; points, seeds. **d**, The 250 strongest weights of one seed (glass brain, dorsal view) at initialisation and after training under the uniform, distance and SC-prior costs, coloured by length (short ≤ 66.5 mm, blue; intermediate, grey; long ≥ 96.6 mm, orange); titles give the fraction of long and short pairs among them.

Finally, we asked whether learned weights resemble resting-state functional connectivity, which the networks never saw. Weights correlated with group FC (Spearman ρ = 0.11–0.23 with placed inputs and outputs), but most of this similarity was explained by anatomy, distance and Yeo-network membership: after double-centring, which also removes node-level effects such as hubness, the remaining correlation was 0.01–0.07 (Fig. 5c). Placement of inputs and outputs, rather than the cost, accounted for most of the residual similarity (partial ρ controlling for SC, distance and network membership: 0.10–0.19 placed versus 0.02–0.03 global). Simulating spontaneous activity of the trained networks through a haemodynamic model gave model FC that did not resemble empirical FC (mean r between −0.01 and 0.01 for every cost; |r| ≤ 0.07 for every network; Supplementary Fig. 5).

Group-level networks therefore reproduce how the cortex is wired and organised into systems, but not how its regions co-fluctuate at rest. Thus preservation of anatomical connection patterns did not imply recovery of spontaneous functional coupling.

### Task-related functional clusters follow information pathways

Having distinguished the sources of modular wiring, we next asked whether task-related functional differentiation was associated with those same anatomical constraints. Following Yang et al.^5^ and Wu et al.^6^, we measured each unit’s variance of activity across trials of each task and clustered units by their normalised task-variance profiles (Fig. 6a,b). With placed inputs and outputs, 68–122 of the 200 units were active in the 20 tasks, and they formed 3–15 functional clusters (silhouette 0.24, higher than with global inputs and outputs, 0.21, P = 1.2 × 10^−4^; Fig. 6g). Functional clusters followed cortical systems: NMI between functional clusters and the Yeo labels of the active units was 0.28 with placed and 0.06 with global inputs and outputs (P = 1.3 × 10^−11^), and exceeded a label-permutation null in every one of the 36 placed networks (z = 2.3–16.5; Fig. 6c). Function matched wiring: mean |W| between units of the same functional cluster exceeded that between clusters in 34 of 36 placed networks (1.14 times, P = 1.3 × 10^−9^), and more so with global inputs and outputs (1.77 times; Fig. 6d), and functional clusters agreed with weight modules beyond chance (NMI z = 1.9 on average, P = 3.5 × 10^−7^). Relative to the uniform cost, the SC prior strengthened this correspondence (within-to-between ratio +0.10, 8 of 9 pairs, P = 0.014) and the alignment of functional clusters with Yeo systems (z +4.5, 7 of 9, P = 0.027), but it did not differ from its length null on any functional measure (all P ≥ 0.21; Fig. 6f). Correlations of unit activity during the tasks resembled resting-state FC weakly, and only with placed inputs and outputs (partial ρ controlling for SC and distance 0.087 versus 0.015 with global inputs and outputs, P = 1.7 × 10^−11^; Fig. 6e). Task-related functional differentiation followed the imposed information pathways; no additional contribution of specific connectome topology beyond its length profile was detected. Whether this specialisation is learned, and whether it is the same thing as the structural modules, required the controls below.

**Fig. 6:**
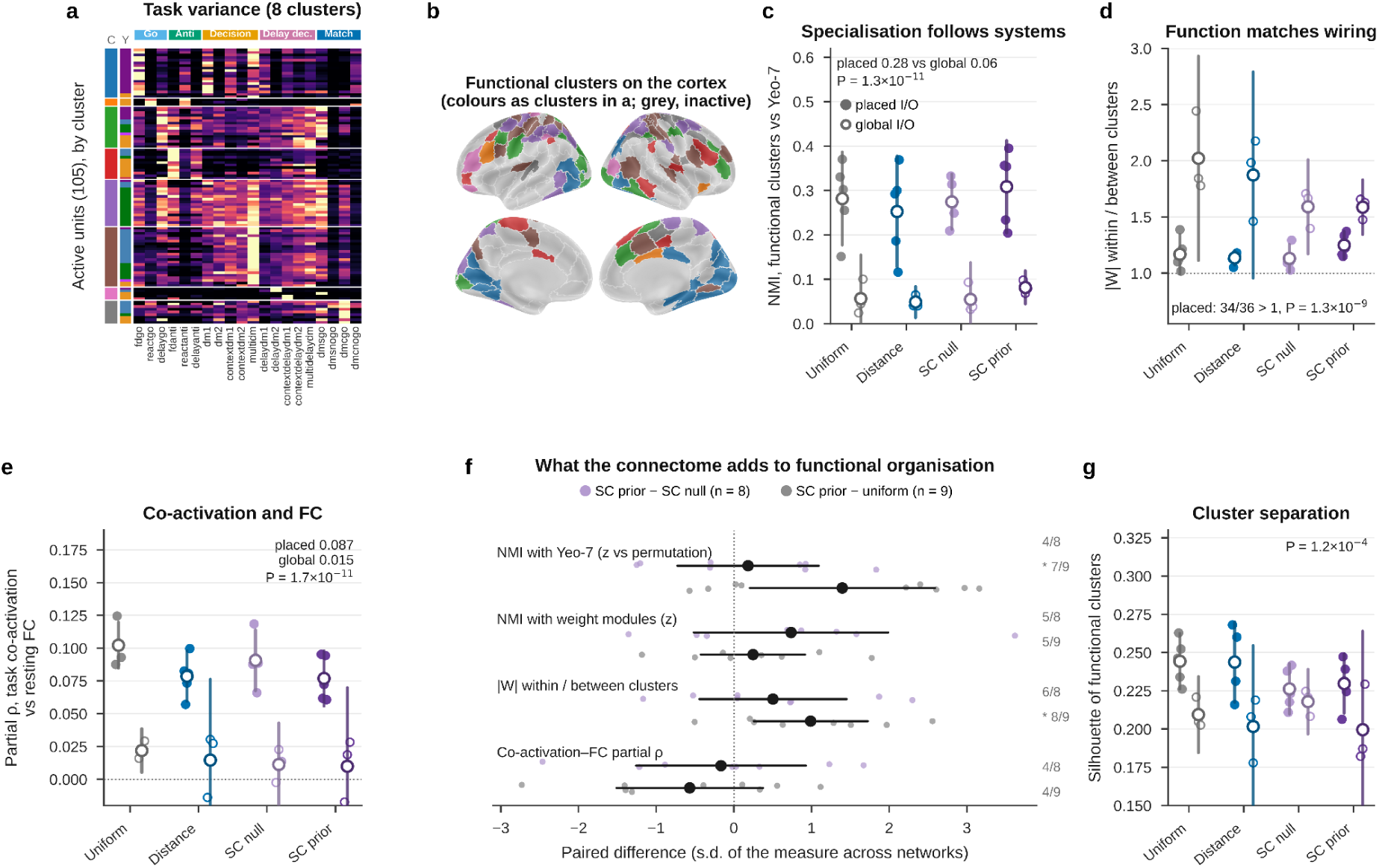
Functional specialisation of units follows where inputs and outputs enter. Functional clusters from task variance (after Yang et al.^5^ and Wu et al.^6^); 20 tasks, λ = 3 × 10^−5^ unless stated. **a**, Normalised task variance of the 105 active units (summed variance > 10^−3^) of one network (SC prior, seed 1, placed inputs and outputs) in 20 tasks, units grouped by functional cluster (k-means, k chosen by silhouette; white lines). Left strips: functional cluster (C) and Yeo network (Y) of each unit; top band: task family (Go, Anti, Decision, Delayed decision, Match). **b**, The same clusters on the inflated cortical surface (left and right hemispheres, lateral and medial views), in the colours of the cluster strip in **a**; grey, inactive units. **c**, NMI between functional clusters and the Yeo labels of the active units with placed (filled; n = 5 seeds) and global (open; n = 3) inputs and outputs; P, Welch t-test, placed versus global over all costs. **d**, Mean |W| between units of the same functional cluster divided by that between clusters; dotted line, 1; count and P over all 36 placed networks (both budgets; one-sample t-test against 1). **e**, Partial Spearman correlation between task co-activation (correlation of unit activity during the tasks) and group resting-state FC, controlling for SC strength and distance. **f**, Paired differences between the SC prior and the SC null (lilac; n = 8 pairs over budget × seed) and between the SC prior and the uniform cost (grey; n = 9) for four measures, in units of the measure’s s.d. across placed networks; black, mean and 95% CI; right, pairs in which the SC prior was higher; *, paired P < 0.05. **g**, Silhouette of the functional clustering. Bars, mean and 95% CI.

**Fig. 7:**
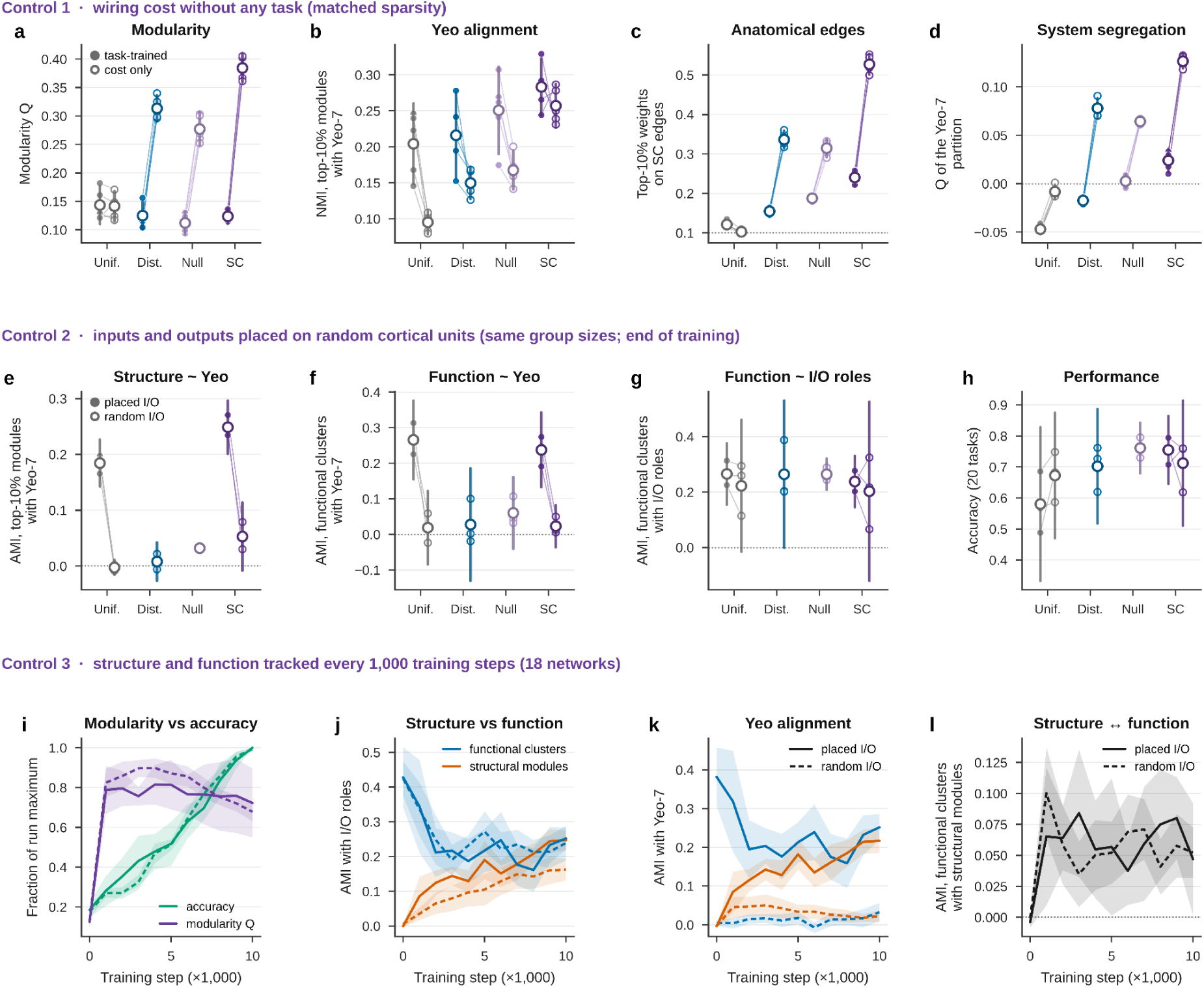
Controls: wiring cost without a task, random input placement and training trajectories. λ = 3 × 10^−5^, 20 tasks. **a**–**d**, Control 1. Each cost applied to the same initial weights as a soft threshold, at the sparsity of the task-trained network with the same cost and seed (open circles, cost only), compared with the task-trained networks (filled; n = 5 seeds; lines join the same seed): modularity Q (**a**), NMI between the modules of the strongest 10% of weights and Yeo-7 (**b**), fraction of the strongest 10% of weights on the 10% strongest group-SC pairs (**c**; dotted line, chance) and Q of the Yeo-7 partition (**d**). **e**–**h**, Control 2. Networks with inputs and outputs on their cortical systems (filled; uniform and SC costs, n = 3 seeds) and on random parcels of the same group sizes (open; all four costs, n = 3 seeds; lines join the same seed) at step 10,000: adjusted mutual information (AMI) between strongest-weight modules and Yeo-7 (**e**), AMI between functional clusters and the Yeo labels of active units (**f**), AMI between functional clusters and input–output role labels (visual input, somatomotor input, rule input, readout, none; **g**), and mean accuracy (**h**); dotted lines, chance (AMI = 0). In **a**–**h**, circles with lines show mean and 95% CI. **i**–**l**, Control 3. The same 18 networks analysed every 1,000 training steps; solid lines, placed (n = 6); dashed, random (n = 12); shading, 95% CI of the mean. **i**, Accuracy (green) and modularity Q (purple), each as a fraction of the run’s maximum. **j**, AMI with input–output role labels of functional clusters (blue) and of strongest-weight modules (orange). **k**, The same with Yeo-7 labels. **l**, AMI between functional clusters and structural modules (Leicht–Newman on |W|) of the active units.

### Control experiments dissociate functional differentiation from modular wiring

To establish what cognitive learning adds to the organisation already constrained by anatomy and information pathways, we considered three alternative explanations: that the structure of the weights comes from the cost alone, that alignment with cortical systems comes only from where inputs and outputs were placed, and that functional clusters may already reflect the input layout before learning and may differ from structural modules. We tested each directly (Fig. 7). Because normalised mutual information rises with the number of clusters, which changes during training, the second and third controls use adjusted mutual information (AMI; chance = 0); the first compares networks of identical sparsity and uses the same NMI as Fig. 4.

First, the task-free control described above (Fig. 7a–d) shows what each cost imposes on its own at the sparsity reached by training. Besides higher modularity, the cost alone placed more of the strongest weights on SC edges (SC prior 0.53 versus 0.24 after training; distance 0.34 versus 0.15; length null 0.31 versus 0.19) and segregated Yeo systems more (Q of the Yeo partition 0.13 versus 0.02 under the SC prior), in 5 of 5 seeds for every structured cost. Training raised only the alignment of the strongest-weight modules with Yeo systems (5 of 5 seeds under the uniform, distance and null costs; 3 of 5 under the SC prior), which the next control traces to input placement.

Second, we trained 12 further networks (four costs, three seeds) with the same numbers of visual, somatomotor, rule and readout units as before but assigned to random cortical parcels (Fig. 7e–h). Random placement markedly reduced alignment with Yeo systems in both structure (AMI of strongest-weight modules with Yeo-7, 0.217 placed versus 0.025 random, 6 of 6 seed-matched pairs under the uniform and SC costs, q ≈ 3.3 × 10^−6^) and function (AMI of functional clusters with Yeo-7, 0.252 versus 0.021, 6 of 6, q ≈ 4.25 × 10^−4^). Even under the SC prior, which carries the connectome’s system structure, randomly placed networks reached a structural AMI of only 0.05. Functional clusters followed the input and output roles wherever these were placed (AMI with role labels 0.252 placed versus 0.213 random, q ≈ 0.50), and differences in accuracy (0.67 versus 0.69, q ≈ 0.66) and modularity (0.138 versus 0.130, q ≈ 0.66) were not detected. This control supports a contribution of information pathway location to system alignment, without establishing equivalence of performance.

Third, we analysed saved weights of six placed and twelve randomly placed networks every 1,000 steps and analysed structure and function at each step (Fig. 7i–l). Structure and function changed in opposite directions. Before any training, functional clusters already reflected input and output roles (AMI 0.43 placed, 0.42 random), and with placed inputs Yeo systems (AMI 0.38), because units that receive the same input vary together; training reduced both (to 0.25 and 0.24 for roles, decreasing in 18 of 18 networks, Wilcoxon P = 0.031 placed and 4.9 × 10^−4^ random; to 0.25 for Yeo systems, 5 of 6, P = 0.063). The structural modules started unrelated to input and output roles (AMI ≈ 0) and became organised around them during training (0.25 placed and 0.16 random at step 10,000; 18 of 18 networks). Functional clusters and structural modules corresponded only weakly at every step (mean AMI ≈ 0.10 at most; 0.05 at the end), although units of the same functional cluster became more strongly connected than units of different clusters (mean |W| ratio 1.01 before training, 2.14 at step 1,000 and 1.20 at the end, above 1 in 17 of 18 networks). Modularity peaked early (median step 4,000; range 1,000–9,000) and ended at 69% of its peak while accuracy continued to rise; after the first 1,000 steps the two were negatively correlated within 13 of 18 networks (median Spearman ρ = −0.56).

Together, these controls distinguish the organisation supplied by anatomical constraints and information pathways from the additional changes acquired during task learning. Sparsity-matched cost-only weights reproduced or exceeded trained modularity, while spatial placement of information pathways accounted for much of system alignment. Task-related clusters were already present before training, and their alignment with shared input–output roles decreased even as structural modules increasingly aligned with those roles. Their weak mutual correspondence throughout training supports a partial dissociation between modular wiring and task-related functional differentiation.

### Individual anatomy shapes learned weights but not individual functional specificity

Having separated the contributions of anatomy and task learning in group models, we next asked whether learning under individual anatomical constraints captures individual differences in human brain organisation. For each of all 573 Cam-CAN participants (18–88 years), we fine-tuned the same group network (SC prior, λ = 3 × 10^−5^, 20 tasks) for 1,000 steps with a cost built from that participant’s SC alone; initial weights, task stream, noise and hyperparameters were identical, so the networks differ only through their owner’s connectome. No functional data entered training. All 573 networks learned the tasks (mean accuracy 0.804, s.d. 0.015, range 0.743–0.844).

We first tested whether the participant-specific anatomical constraint was reflected in the learned weights, as a manipulation check. As expected, the change of each network’s weights from the group reference matched the change of its owner’s SC prior from the group prior better than that of any other participant in all 573 cases (own − others ρ = 0.088; permutation P < 0.001; Fig. 8a,b,e). We then asked whether the weights preferentially corresponded to the same participant’s independently measured FC. No such specificity was detected: the participant-specific part of the learned weights was no more similar to the participant’s own FC than to anyone else’s (own − others ρ = 0.0002; identification 0.5%, chance 0.17%; P = 0.31; Fig. 8c,e). We evaluated this negative result against a direct empirical SC–FC benchmark, not a theoretical upper bound. The participant-specific part of each person’s own SC predicted their own FC only marginally better than other people’s (own − others ρ = 0.0065, P = 0.002) and identified nobody above chance (0.2%; Fig. 8d,e). The direct edge-pattern benchmark showed weak individual specificity; it does not exclude stronger predictions using alternative non^li^near or dynamical models.

**Fig. 8:**
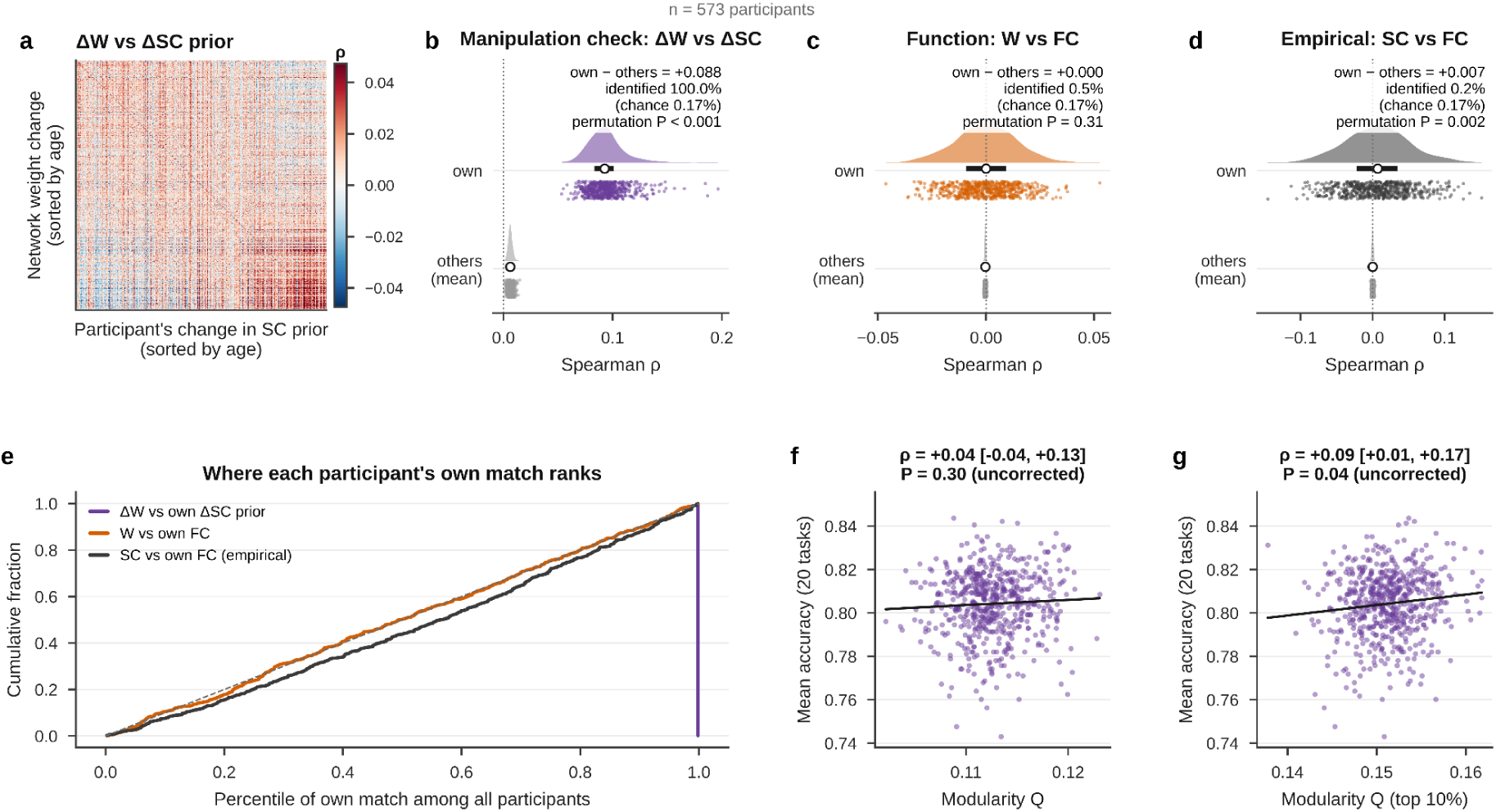
Networks trained on each participant’s own connectome carry their owner’s anatomy but not their owner’s functional connectivity. One network per participant (n = 573), fine-tuned from the same group network with a cost built from the participant’s SC only; no functional data entered training. a, Spearman correlation between each network’s weight change from the group reference (rows) and each participant’s change of SC prior from the group prior (columns), both sorted by age. b–d are raincloud plots (half violin, individual participants, and median with interquartile range). b, Manipulation check: correlation with the participant’s own SC change (purple, own) and mean correlation with all other participants (grey, others). Because each network is trained with its owner’s SC, this similarity is expected by construction. c, Correlation between the participant-specific part of each network’s weights (|W| minus the mean over participants) and the participant-specific part of the participant’s own resting-state FC (orange) versus that of others (grey). d, Empirical ceiling: the same comparison with each participant’s own SC (log-transformed, participant mean removed) in place of the network. e, Cumulative distribution of the percentile of each participant’s own match among all 573 candidates for the comparisons in b–d; dashed line, chance. Identification is the fraction of participants whose own match ranks first; permutation P from 1,000 permutations of participant labels. f,g, Mean accuracy over the 20 tasks against modularity of all weights (f) and of the strongest 10% of weights (**g**) across the 573 networks; line, least-squares fit; Spearman ρ with 95% bootstrap CI and uncorrected P.

Wu et al. found that more modular networks perform better^6^. Across our 573 individual networks, which differ only in their wiring cost, modularity was unrelated to accuracy (Spearman ρ = 0.04, 95% CI −0.04 to 0.13, q ≈ 0.60; Fig. 8f), as were alignment with Yeo networks (ρ = −0.01, q ≈ 0.91) and the fraction of the strongest weights on SC edges (ρ = −0.005, q ≈ 0.91). Modularity of the strongest 10% of weights showed a weak positive association (ρ = 0.09, 95% CI 0.01 to 0.17, q ≈ 0.152; Fig. 8g), with a similar coefficient after controlling for age. Together with the negative association across group networks (Fig. 3), this suggests that the link between modularity and performance is not a general property of task-trained networks but depends on what produces the variation in modularity. Thus individual anatomy was reflected in trained weights, but the present models did not recover individual-specific resting FC or a robust positive modularity–performance association.

### Task-related affinities improve network statistics but not anatomical specificity

We next examined the complementary question of whether cognitive-task information can explain the specific anatomical connections themselves, rather than only their aggregate network statistics. Wu et al. proposed that a wiring rule combining distance with the co-activation of units in task-trained networks reproduces human connectomes^6^. We tested this rule on every participant with generative network models^22,23^, taking the co-activation term K from networks trained with the uniform cost — networks that never received any anatomical information, so that the test is not circular (Fig. 9a–d). Models grew 1,990 edges with probability proportional to *D*^η^*K*^γ^ and were scored by energy, the largest Kolmogorov–Smirnov distance between model and participant in degree, clustering, betweenness and edge length^22^.

**Fig. 9:**
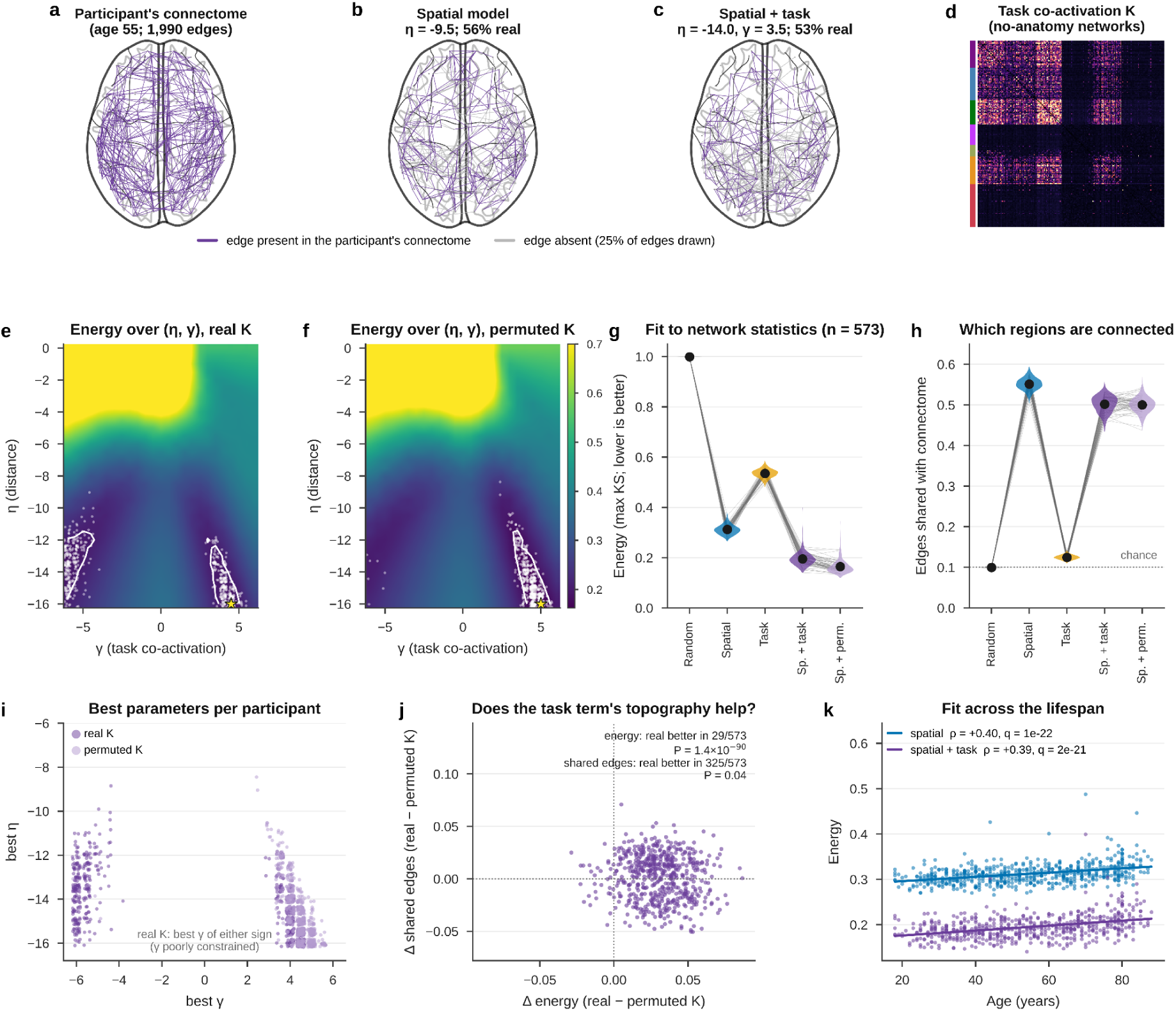
A task-derived wiring rule reproduces the statistics but not the layout of individual connectomes. Generative network models of each participant’s SC (binarised at 10% density, 1,990 edges; n = 573). **a**, Connectome of one participant (median age) on a glass brain (dorsal view). **b**,**c**, One synthetic network from the participant’s best spatial (**b**) and spatial + task (**c**) models, with fitted parameters and the percentage of synthetic edges present in the participant’s connectome; purple, edges present in the connectome; grey, absent. For legibility, a random 25% of edges is drawn in **a**–**c**. **d**, Task co-activation K (correlation of unit activity during the 20 tasks, negative values set to zero, mean of five seeds) of networks trained with the uniform cost and placed inputs and outputs, which had no distance or SC wiring penalty but used cortical-system-based input/output locations; regions ordered by Yeo network (left colour bar). **e**,**f**, Energy of the spatial + task model over the parameter grid with the real (**e**) and the node-permuted (**f**) K, averaged over 20 participants (one synthetic network per grid point and participant); white contour, within 0.02 of the minimum; star, minimum; white dots, best parameters of all 573 participants (jittered). **g**, Energy (maximum Kolmogorov–Smirnov distance across degree, clustering, betweenness and edge length; lower is better) of five models: random; spatial (*D*^η^); task (*K*^γ^); spatial + task (*D*^η^*K*^γ^); and spatial + task with K’s node labels permuted (Sp. + perm.). Violins, all participants; black dots, means; grey lines, 60 randomly selected participants. **h**, Fraction of synthetic edges present in the participant’s connectome; dotted line, chance (0.10). **i**, Best (η, γ) of every participant for the real and the permuted K (jittered). **j**, Per participant, energy and edge overlap of the spatial + task model with the real K minus those with the permuted K; counts are participants in which the real K was better; Two-sided paired Wilcoxon signed-rank tests; BH FDR is the intended correction across six model comparisons. The unchanged figure shows the original Holm-adjusted values; exact BH values require the raw tests. **k**, Energy of the spatial and spatial + task models against age; lines, least-squares fits; Spearman ρ with FDR q.

The results reproduce Wu et al.’s observation and then qualify it (Fig. 9g,h,j). Distance alone fitted far better than random wiring (energy 0.31 versus 1.00), task co-activation alone fitted less well (0.54), and adding co-activation to distance improved the fit in all 573 participants (0.19; q < 10^−90^; conservative upper bound). But energy compares distributions and is blind to which regions are connected. When K’s node labels were randomly permuted — keeping its distribution but destroying its cortical layout — the fit improved further (0.16), and the real K beat the permuted K in only 29 of 573 participants (q < 10^−89^; conservative upper bound). Measured by edge overlap, which does depend on location, the distance model placed 55.1% of its edges on the participant’s own connections (chance 10%), task co-activation alone 12.5%, and adding co-activation to distance lowered the overlap to 50.2% in every participant. The real K exceeded the permuted K by only 0.2 percentage points (325 of 573 participants, q ≤ 0.038; conservative upper bound), and this small advantage reversed when the parameter grid was widened. Energy landscapes showed why (Fig. 9e,f,i). With the real K, low energy was reached in two separate valleys, one with positive and one with negative γ, and the best γ of individual participants was negative in 45% and positive in 55%; indicating that low distributional error could be obtained with affinities of either sign. With the permuted K, a single valley at positive γ sufficed (best γ positive in 99% of participants). The task term thus improves the fit mainly by reshaping degree and clustering distributions, which is consistent with an effect of the affinity distribution rather than its specific spatial arrangement. A wider parameter grid, tested in 60 participants, improved the fit of the combined models slightly but left every conclusion unchanged (Supplementary Note 5).

Across the lifespan, both models fitted older connectomes less well (energy versus age: distance ρ = 0.40, distance + task ρ = 0.39; both q < 10^−20^; Fig. 9k), and the improvement from adding the task term became slightly smaller with age (ρ = −0.10, q = 0.024). Thus an improved fit to connectome statistics did not translate into improved edge recovery under the distribution-based optimisation objective.

### Age-related differences in modelled system segregation reflect anatomical organisation

Finally, we asked whether cross-sectional age differences in modelled cortical organisation were accounted for by the anatomical prior or remained after accounting for it. Accuracy did not change with age (ρ = −0.01, q = 0.80; Supplementary Fig. 6a), nor did modularity, alignment with Yeo networks, the long-range share of weight or the fraction of the strongest weights on SC edges (all |ρ| ≤ 0.05, q ≥ 0.49; Supplementary Fig. 6b–e). Two measures did change, and in both cases the cost matrix explained most of the effect ( Supplementary Fig. 6e). Modularity of the Yeo partition declined with age (ρ = −0.19, q = 2.2 × 10^−5^), in line with reduced segregation of functional systems in older adults^12,13^, but it declined at least as strongly in the participants’ cost matrices themselves (ρ = −0.30) and vanished when the cost matrix was controlled for (partial ρ = 0.002, P = 0.97). Modularity of the strongest weights increased slightly (ρ = 0.11, q = 0.024), much less than in the cost matrices (ρ = 0.36); a small part remained when the cost matrix was controlled for (partial ρ = 0.10, P = 0.021) but not in the DVARS-adjusted sensitivity analysis (ρ = 0.08, P = 0.063; 496 participants with motion estimates).

Older participants’ networks departed further from the group network (ǁΔWǁ, ρ = 0.14, q = 0.002), consistent with anatomical variability; the association was weaker in the DVARS-adjusted subset (ρ = 0.06, P = 0.20). Resemblance between the learned weights and the participant’s own FC fell with age (ρ = −0.26, q = 2.6 × 10^−9^; −0.18 after adjustment for fMRI-derived DVARS), although in the empirical data SC–FC coupling rose with age (ρ = 0.20, q = 1.0 × 10^−5^), and the decline persisted when empirical coupling was controlled for (partial ρ = −0.23, P = 3.0 × 10^−8^). Thus age-related differences in modelled system segregation were statistically accounted for by the anatomical prior, whereas the model did not reproduce the observed age-related increase in empirical SC–FC coupling.

## Discussion

Cortical systems combine specialised processing with distributed coordination^1,2,3,4^. Whether this organisation reflects constraints on anatomical wiring or arises through cognitive learning is a central question in systems neuroscience. Our model comparisons distinguish the contributions of these processes rather than treating them as mutually exclusive explanations. In the models, increasing the wiring penalty consistently increased modularity in direction, and a sparsity-matched cost-only control reproduced or exceeded trained modularity. The location of information pathways, by contrast, strongly influenced the spatial correspondence of structural modules and task-related clusters with cortical systems. The latter were present before training, and their correspondence to input–output roles declined as structural modules increasingly aligned with those roles. Together, these controls suggest that anatomical constraints account for substantial aspects of cortical-like modular wiring, whereas cognitive learning reorganises an architecture and task-related functional differentiation that are already constrained by the distribution of information pathways.

This distinction helps reconcile accounts of brain-like organisation based on task learning and wiring economy^1,6,7^. Wu et al. found that multitask learning, particularly incremental learning under limited capacity, can enhance modularity^6^. Our comparison used interleaved tasks and graded penalties, not the same incremental-learning regime. Under these conditions the task-number effect was less consistent than the effect of increasing the penalty, and more modular group networks were less accurate. A stronger penalty can reduce available recurrent capacity while increasing modularity, so the negative association does not imply that modularity itself impairs cognition. In empirical brain networks, functional integration during demanding behaviour can accompany improved performance^4^, but activity-based integration is distinct from modularity of recurrent weights. The sparsity-matched control establishes a structural baseline conditioned on final sparsity, not an independent prediction of how much sparsity training produces. The observed trajectories support the possibility that task optimisation redistributes connectivity away from the strongly modular architecture permitted by the penalty; the result does not rule out task-induced modularity under other training schedules or constraints.

Information pathway location offers a complementary explanation for functional differentiation. Empirical studies identify both specialised processing and distributed integration across cortical systems^3,4^, while computational studies show that anatomy can constrain network dynamics without task learning^10,11,24,25^. The random-placement control addresses the concern that Yeo labels were used both to assign information pathways and to assess system alignment: retaining group sizes while relocating the pathways markedly reduced alignment with Yeo systems, whereas functional clusters retained correspondence to the assigned roles. This establishes the influence of placement in the model, not the developmental origin of biological cortical systems. Functional clusters were already apparent in untrained networks, plausibly because units receiving related signals have similar task-variance profiles. Their subsequent weaker correspondence with input roles, accompanied by increasing structural alignment with those roles, shows that learning can reshape the two organisations differently. The weak AMI between clusters and weight modules does not imply independence: within-cluster weights increased early in training. Comparing trained networks with the length-matched prior and the cost-only baseline further shows that the connectome supplies system-level information without necessarily amplifying it through task optimisation. These results motivate separate empirical tests of functional response profiles and anatomical architecture.

Individual models impose a more stringent test of anatomical specificity. Resting-state functional connectivity depends on direct and indirect interactions and regional physiological properties^8,9,10^, and contains identifiable individual information^15^. Direct SC–FC correspondence in our cohort offered only a small own-participant advantage. Recent studies likewise stress the importance of group-average benchmarks when evaluating individual predictions^16,17^, although supervised approaches can recover modest individual-specific effects^17^. The present task-trained networks did not reproduce group resting FC in noise-driven simulations, and the individual analysis compared trained weights, not simulated individual FC, with empirical FC. Thus their failure to recover individual functional specificity cannot establish a biological information ceiling. It instead bounds the explanatory ability of this model and mapping. A related distinction concerns generative wiring rules^6,22,23^: adding task-related affinity improved distributional fit, but permuting its spatial arrangement improved that fit further and adding affinity reduced edge overlap relative to distance alone. Because parameters were selected to minimise distributional error, the result does not exclude a benefit under an edge-prediction objective. The two analyses jointly illustrate why statistical resemblance to brain networks is insufficient evidence for individual anatomical or functional specificity.

Age-related differences provide another test of the information encoded by anatomical priors. The fixed-Yeo modularity of learned weights decreased with age, resembling the direction of functional system segregation differences reported in older adults^12,13^. This measure, however, quantifies the segregation of model weights rather than fMRI activity. The corresponding association was stronger in the anatomical prior and the residual association was close to zero after accounting for it. Conversely, weight–FC correspondence declined with age while empirical edgewise SC–FC coupling increased. The indices are not interchangeable, and prior work shows that structure–function relationships vary with measurement and age^10,14^. Our cross-sectional results therefore support statistical accounting of modelled segregation by anatomy, rather than a causal account of age-related functional changes. The absence of a detectable age association with model task accuracy similarly does not establish preserved human cognition.

Several limitations define the scope of the findings. Each model unit represents a cortical parcel rather than a neuronal population, and abstract tasks do not capture the full range of human cognition. Tractography estimates are undirected and noisy; length-matched surrogates control distance dependence but not all tractography biases. Input and output locations were specified using cortical systems, and the random-placement control cannot establish that the chosen biological assignment is uniquely appropriate. Cost-only weights were matched to the sparsity achieved by the trained networks. Few independent seeds were available in group and control experiments, and repeated seed identities across costs may induce dependence; small or absent effects should not be interpreted as equivalence unless formally tested. Individual fine-tuning began from a common group model and did not optimise spontaneous dynamics. The age analysis is cross-sectional; fMRI-derived DVARS is an indirect signal-variability proxy, not diffusion-MRI motion, and differences between full-sample and DVARS-adjusted analyses can also reflect sample selection. Generative-model parameters sometimes reached grid boundaries, and their sensitivity to how zero affinities are handled when exponents are negative should be established from the implementation. Future work should test regional biological heterogeneity, independent task recordings and alternative learning regimes.

In summary, the organisation of cortical-like systems in our models cannot be attributed to cognitive learning alone. Anatomical wiring constraints account for much of modular architecture at matched sparsity, while the spatial distribution of information pathways constrains task-related functional differentiation even before training. Learning reshapes both forms of organisation, but does not necessarily amplify pre-existing anatomical system structure. The individual and lifespan analyses further delimit the explanatory scope of this account. These findings distinguish what anatomical wiring makes possible from what cognitive learning adds, providing a framework for investigating the origins of human cortical organisation.

## Methods

### Participants

We used data from the Cambridge Centre for Ageing and Neuroscience (Cam-CAN) cohort^18,19^. Structural and functional imaging data were processed with the pipelines of our previous study of this cohort^26^, summarised below. The analyses include the 573 participants (18–88 years, mean 54.4 ± 18.1) for whom both a structural and a functional connectome were available.

### MRI acquisition

T1-weighted, diffusion-weighted and resting-state functional MRI were acquired in one session at the MRC Cognition and Brain Sciences Unit, Cambridge, UK. Resting-state fMRI used a gradient-echo echo-planar imaging sequence (repetition time 1,970 ms, echo time 30 ms, flip angle 78°, field of view 192 × 192 mm^2^, voxel size 3 × 3 × 4.44 mm^3^, 32 axial slices, about 8 min 40 s). Acquisition details of the T1-weighted and diffusion-weighted images are given in refs. 9,10.

### Functional MRI preprocessing and functional connectivity

Raw DICOM data were converted to the Brain Imaging Data Structure^27^ with HeuDiConv v0.13.1. Anatomical and functional preprocessing used fMRIPrep 23.0.2 (ref. 22), built on Nipype 1.8 (ref. 23): intensity normalisation, skull stripping, tissue segmentation, cortical surface reconstruction and spatial normalisation to MNI space; head-motion correction, slice-timing correction and co-registration to the participant’s T1-weighted image. Time series were parcellated with the Schaefer 200-parcel, 7-network atlas^20^. Confounds were regressed with the ‘simple’ strategy (high-pass filtering, motion and tissue-based signals, linear detrending and z-scoring). Each participant’s FC was the matrix of zero-lag Pearson correlations between regional time series; group-mean FC was averaged in Fisher-z space. FC was never used to train any network; it served only to test them.

### Diffusion MRI preprocessing and structural connectivity

Diffusion-weighted images were preprocessed with QSIPrep 0.17.0 (ref. 24): denoising, Gibbs-ringing removal, bias-field correction, intensity normalisation, head-motion and eddy-current correction, and registration to standard space. Structural connectivity was reconstructed with the ‘mrtrix_multishell_msmt_ACT-hsvs’ pipeline: multi-shell multi-tissue constrained spherical deconvolution^28^, probabilistic iFOD2 tractography with anatomically constrained tractography, and SIFT2 streamline weighting^29^. Nodes 1–200 of the resulting 252-region connectome are the Schaefer-200 cortical parcels in 7-network order (streamline length correlated with parcel-centroid Euclidean distance at r = 0.85); the 52 non-cortical nodes were discarded. Group SC is the mean SIFT2-weighted matrix, symmetrised. Euclidean distances are between MNI centroids of the parcels.

### Recurrent network

We used the leaky recurrent network and the 20 cognitive tasks of Yang et al.^5^ as implemented by Wu et al.^6^, with one recurrent unit per cortical parcel (N = 200):

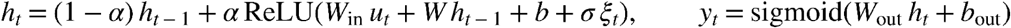

with α = dt/τ = 20/100 ms, 85 inputs (fixation, two rings of 32 units, 20 rule units), 33 outputs and *ξ*_t_ standard Gaussian noise (σ = 0.05), applied during training and testing. The original implementation draws noise from a uniform distribution on [0, σ), which has a positive mean; we used zero-mean noise so that noise does not act as a constant drive. The recurrent matrix W is dense (all 39,800 off-diagonal entries are trainable, self-connections fixed at zero) and was initialised as a random orthogonal matrix scaled by 0.5.

### Placed inputs and outputs

Unless stated otherwise, inputs and outputs were restricted to anatomically plausible networks of the Yeo-7 partition^21^: the fixation input and the first stimulus modality projected only to Visual units, the second modality only to Somatomotor units (which include auditory cortex in this partition), rule cues only to Frontoparietal control units, and the response was read out only from Dorsal attention units (frontal eye field and intraparietal sulcus). Weights outside these blocks were set to zero and their gradients masked, so that stimulus information had to travel through the recurrent matrix to reach the readout. In the global control every unit received every input and contributed to the readout, as in the original model.

### Soft wiring costs

#### Training minimised

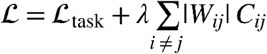

where the task loss is the mask-weighted mean squared error of the original code and C is a fixed cost matrix. We compared four costs, each scaled to a mean of 1 over off-diagonal pairs so that λ has the same meaning across them. Uniform: *C*_ij_ = 1 (an L1 penalty with no spatial information). Distance: *C*_ij_ is the Euclidean distance between parcel centroids (wiring economy). SC prior: *C*_ij_ = 1 − rank(SC_ij_), with ranks scaled to [0, 1] over pairs and pairs without streamlines costing 1, so that the strongest anatomical connections are nearly free. SC length null: the SC prior built from a surrogate SC in which streamline strengths were permuted among pairs within 20 quantile bins of Euclidean distance (symmetrically); this keeps how connection strength falls with distance but destroys which specific pairs are connected. A new surrogate was drawn for every training seed. A fifth cost, distance multiplied by the communicability of |W| (the spatially embedded RNN of Achterberg et al.^7^), was run as an exploratory comparison (Supplementary Fig. 2).

### Training

Networks were trained with Adam^30^ (learning rate 10^−3^, batch 64, online trial generation) for 10,000 steps with gradient-norm clipping at 1.0 (dense unclipped networks diverged). Multitask networks were trained on all 20 tasks interleaved, with the two context-dependent decision tasks sampled five times as often as the others; single-task networks were trained on dm1. The main grid was placed inputs and outputs × four costs × two task loads (1 or 20 tasks) at λ = 3 × 10^−5^ (5 seeds each), a weaker budget λ = 10^−5^ for 20 tasks (5 seeds) and the global input–output control at λ = 3 × 10^−5^ for 20 tasks (3 seeds). Within a seed, all costs share the same initial weights and task stream. Network measures were logged every 500 steps. Accuracy is the fraction of 128 test trials per task with correct fixation and a response within 0.2π of the target. Four networks at the weaker budget (distance seed 4, SC prior seed 4, SC null seeds 3 and 4) produced non-finite losses within the first 500 steps; they were excluded from all analyses, leaving 70 of the 74 main-grid, global-control and exploratory networks (including two exploratory distance × communicability networks); the 12 random-placement and six retrained placed networks are additional control runs, and none diverged at λ = 3 × 10^−5^.

### Individual networks

For each participant we fine-tuned one group network (SC prior, λ = 3 × 10^−5^, 20 tasks, seed 1) for 1,000 further steps with the cost built from the participant’s own SC (*C*_i_ = 1 − rank(SC_i_), as above). Starting weights, task stream, noise and all hyperparameters were identical across participants, so differences between their networks arise only from their own connectome. No functional data entered training. As a reference, the same group network was fine-tuned with the group SC cost. Each network was tested on 64 trials per task.

### Network measures

All measures use |W| with the diagonal removed. Directed modularity Q: Leicht–Newman spectral method^31^ as implemented in bctpy^32^, on all weights and on the strongest 10% of weights. Alignment with functional systems: normalised mutual information (NMI) between the detected modules and the Yeo-7 partition, and Q of the fixed Yeo-7 partition. Overlap with anatomy: fraction of the strongest 10% of weights that fall on the 1,990 strongest group-SC pairs (10% density; chance 0.10), and Spearman correlation of symmetrised |W| with SC and with distance. Sparsity: fraction of weights below 1% of the maximum. Long-range share: fraction of total |W| on long pairs (≥ 96.6 mm, the upper third of pairwise distance); short pairs are ≤ 66.5 mm (the lower third). Retention: mean |W| of short or long pairs after training divided by the same at initialisation. Weight–FC similarity: Spearman correlation between symmetrised |W| and group FC over the 19,900 pairs, then partial correlations (on ranks) controlling for SC strength and distance, and additionally for same-network membership, and finally the same after double-centring both matrices (subtracting row and column means), which removes node-level effects such as hubness. Units without inputs or outputs: to separate the effect of the cost from that of input placement, modules were detected within the subgraph of the ventral attention, limbic and default units (Yeo networks 4, 5 and 7; units that receive no input and send no output under placed inputs and outputs), and compared with their Yeo labels by NMI; the within-network share is the fraction of |W| among these units that lies within a Yeo network, divided by the fraction of pairs that do.

### Simulated resting activity

To ask whether trained networks reproduce resting FC, we ran each network with zero input and Gaussian noise (σ = 0.5) for 4 × 261 volumes after 40 s of burn-in, convolved unit activity with a canonical double-gamma haemodynamic response and sampled it at the fMRI repetition time (1.97 s). Model FC was the Fisher-z average over four repetitions.

### Functional clusters

Each trained network was run on 64 test trials of every task with the training noise. A unit’s task variance for a task was the variance of its activity across trials, averaged over time^5^. Units whose summed task variance exceeded 10^−3^ were considered active. Each active unit’s 20 task variances were divided by their maximum, and the profiles were clustered with k-means (10 initialisations), choosing k between 3 and 15 by the highest silhouette score^5,6^. We compared functional clusters with the Yeo labels of the active units and with the weight modules (Leicht–Newman on |W|) by NMI, expressed also as z against 200 random permutations of the labels, and computed the mean |W| between units of the same cluster divided by that between clusters. Task co-activation was the Pearson correlation of unit activity over time and trials in each task, with negative values set to zero, averaged over the 20 tasks; it was compared with group FC by Spearman and partial Spearman correlation (controlling for SC strength and distance).

### Control experiments

#### Wiring cost without a task

To construct a cost-only baseline conditional on final trained sparsity, we applied it to the same initial weights W₀ as a proximal (soft-threshold) step, W = sign(W₀) max(|W₀| − τC, 0), with τ chosen by bisection so that the fraction of near-zero weights (< 1% of the maximum) equalled that of the task-trained network with the same cost, budget (λ = 3 × 10^−5^, 20 tasks) and seed. Optimising the penalty alone with Adam was not informative, because Adam normalises each weight’s update and therefore shrinks all weights at the same rate whatever their cost; those networks ended near noise for every cost (Q ≈ 0.03). Structural measures were computed exactly as for the trained networks and compared with them by seed.

#### Random placement of inputs and outputs

Visual, somatomotor, rule and readout units were assigned to disjoint random sets of parcels of the same sizes as the placed groups (29, 35, 30 and 26 units; one random layout per seed), and networks were trained with each of the four costs (λ = 3 × 10^−5^, 20 tasks, seeds 1–3, otherwise identical to the main networks). Placed networks with the uniform and SC costs were retrained with the same seeds for this comparison; training is deterministic for a given seed, and the retrained networks were identical to the original ones in five of six cases (the sixth differed by ΔQ = 0.004).

#### Training trajectories

For these 18 networks, weights were saved every 500 steps, and at steps 0, 1,000,…,10,000 we computed modularity, the modules of the strongest 10% of weights, accuracy (64 trials per task) and functional clusters as above. Input–output role labels marked each unit as visual input, somatomotor input, rule input, readout or none. Because NMI increases with the number of clusters, which changed during training (median 3 clusters at step 0 and up to 15 later), modules and clusters were compared with Yeo-7, role labels and each other by adjusted mutual information (AMI; expected value 0 under random labelling). Placed and random networks were compared by paired t-tests over seed-matched pairs (uniform and SC costs, n = 6), and step 0 with step 10,000 by two-sided Wilcoxon signed-rank tests within each placement. Multiple outcome contrasts form families for BH FDR adjustment; full raw vectors should be verified before interpreting endpoint significance.

### Generative network models of individual connectomes

Following Wu et al.^6^, we asked whether a wiring rule derived from task-trained networks reproduces each participant’s structural connectome. Each participant’s SC was symmetrised and binarised at 10% density (the 1,990 strongest pairs). Synthetic networks with the same number of edges were grown by adding edges with probability proportional to *D*_ij_^η^*K*_ij_^γ^, where D is Euclidean distance and K the task co-activation (above) of networks trained with the uniform cost and placed inputs and outputs, averaged over five seeds — networks without a distance or connectome wiring penalty, but with cortical-system-based input and output placement. Because the probabilities do not change as edges are added, sequential growth is equivalent to weighted sampling without replacement, which we performed with the Gumbel top-k method^33^. We compared five models: random (η = γ = 0), spatial (η), task (γ), spatial + task (η, γ), and spatial + task with K’s node labels randomly permuted for each participant, which keeps the distribution of co-activation but not its placement on the cortex. η was searched from −16 to 0 and γ from −6 to 6 in steps of 0.5; the range of ±3 used by Wu et al.^6^ was too narrow, because the best spatial exponent lay near −9. Because the optimum of the combined models sometimes lay at the edge of this grid, we refitted 60 randomly chosen participants with η from −30 to 0 and γ from −12 to 12 (Supplementary Note 5). Model fit was the energy of Betzel et al.^22^, the maximum Kolmogorov–Smirnov distance between the synthetic and empirical distributions of degree, clustering coefficient, betweenness centrality and edge length. To reduce optimism associated with selecting the best stochastic grid point, the energy of the best grid point was re-estimated as the mean over ten new synthetic networks. Because energy compares distributions and is blind to which regions are connected, we also report edge overlap, the fraction of synthetic edges present in the participant’s connectome (chance 0.10). Models were compared by two-sided paired Wilcoxon signed-rank tests across all 573 participants with BH FDR across the six model comparisons as the revision target (exact adjusted values require the complete raw P-value vector). To visualise the energy landscape, the spatial + task model was evaluated at every grid point with the real and the permuted K for 20 participants (the median-age participant and 19 chosen at random; one synthetic network per point), and the landscapes were averaged.

### Brain visualisation

Brain maps and brain networks were drawn with Nilearn^34^. Parcel-wise maps were projected from the Schaefer-200 volumetric atlas (7-network order, MNI152 1 mm) onto the fsaverage5 surface by nearest-most-frequent sampling between the white and pial surfaces, with small sampling gaps outside the medial wall filled from neighbouring vertices, and rendered on the inflated surface with sulcal shading. Networks were drawn on Nilearn glass brains at the parcel centroids.

### Statistics

The revision adopts the Benjamini–Hochberg FDR procedure for multiple comparisons within test families addressing a common scientific question. Here q denotes an FDR-adjusted P value; significance is assessed at q < 0.05. Existing q values are retained. Approximate BH values are calculated from the complete reported P-value vectors for task-number contrasts (four costs), random-placement contrasts (five reported outcomes) and individual accuracy associations (four metrics). Where a complete raw vector or its correction status is unavailable, original P values are retained provisionally and flagged for source-output verification; exact BH values cannot be inferred from Holm-adjusted values. For the same comparison family, BH values are no larger than the corresponding Holm values; the reported bounds in the generative analysis are conservative, not exact. The original figure artwork is retained. Comparisons between costs were paired by seed (two-sided paired t-tests), with bootstrap 95% confidence intervals (10,000 resamples) and *d*_z_. To test what the specific connectome adds beyond its length profile, the SC prior and SC null were compared in all 13 matched conditions with placed inputs and outputs (budget × task load × seed, excluding diverged runs), with paired t-tests, Wilcoxon signed-rank tests and the number of pairs in which the SC prior was higher. Equivalence of accuracy between them used two one-sided paired t-tests (TOST) with a margin of ±0.03. To separate what networks inherit from their cost from what they learn, every structural measure was also computed on each cost matrix itself, converted to a prior *P* = 1 − *C*/max *C* and analysed exactly like |W|; for each matched pair, the SC prior − SC null difference between networks was compared with the difference between the two cost matrices by a one-sample t-test. Effects of task load and budget were paired by seed; placed versus global inputs and outputs used Welch t-tests. Structural specificity (a manipulation check, since each network is trained with its owner’s SC) compared each network’s weight change from the reference with the change of its own SC prior from the group prior against the same for every other participant. Functional specificity compared the participant-specific part of each network’s symmetrised |W| (the mean over participants removed) with the participant-specific part of the participant’s own FC against that of every other participant; the direct empirical benchmark repeated this with each participant’s log-transformed SC in place of |W|. All three used Spearman correlations over the 19,900 pairs, the mean of own minus mean-other correlation with significance from 1,000 permutations of participant labels, and identification accuracy (the fraction of participants whose own match ranked first; chance 1/573). Associations between network measures and accuracy across the 573 networks are Spearman correlations with 2,000-sample bootstrap confidence intervals, also as partial correlations controlling for age, and BH FDR-corrected across the four reported measures; the revised approximate q values were calculated from rounded reported P values. Age associations are Spearman correlations with 2,000-sample bootstrap confidence intervals, FDR-corrected across metrics^35^. Inherited-versus-learned tests are partial Spearman correlations between age and a network measure, controlling for the same measure computed on the participant’s cost matrix. An fMRI-derived signal-variability proxy for motion was indexed by DVARS (mean root-mean-square frame-to-frame change of the detrended, z-scored parcel time series; available for 496 of the 573 participants) and entered as a covariate in a sensitivity analysis; all main analyses use all 573 participants. Models were implemented in PyTorch^36^ and run on CPU.

## Data availability

Cam-CAN data are available from the Cam-CAN data repository on application (https://cam-can.mrc-cbu.cam.ac.uk/dataset/); processing followed ref. 26. Group and individual cost matrices, learned recurrent matrices and all per-network and per-participant metrics generated in this study will be deposited in a public repository upon publication. Source data are provided with this paper.

## Code availability

The RNN implementation and cognitive tasks are from the modular-brain-rnn repository of Wu et al.^6^ (https://github.com/brain-intelligence-lab/modular-brain-rnn); we modified it to use dense recurrent weights with a soft wiring cost, zero-mean noise and anatomically placed inputs and outputs. Our code (cost construction, placed inputs and outputs, training, individual fine-tuning, network measures, statistics and figures) will be released on GitHub and archived on Zenodo upon publication.

## Acknowledgements

Data collection and sharing for this project were provided by the Cambridge Centre for Ageing and Neuroscience (Cam-CAN). Cam-CAN funding was provided by the UK Biotechnology and Biological Sciences Research Council (grant BB/H008217/1), together with support from the UK Medical Research Council and University of Cambridge, UK.

## Author contributions

[To be completed.]

## Additional information

Supplementary Information is appended to this manuscript. Correspondence and requests for materials should be addressed to X.L.

## Supplementary Information

### Supplementary Note 1 — Why a soft wiring cost instead of a connectome mask

In our previous models, recurrent connections outside an edge-matched binary connectome mask were forbidden. Two observations from that design motivated the present one. First, the modularity of the trained network was almost entirely that of the mask: Q of the unweighted mask explained about 98% of the variance in Q after training, and learning changed Q by less than 0.04 even after about 3 million training trials. Comparisons of modularity between masks therefore largely compared the masks themselves. Second, with global inputs and outputs, every edge-matched sparse wiring — the empirical connectome, its length-preserving null, short-only, long-only and random wiring — learned the 20 tasks equally well, because inputs reached and outputs were read from every unit, so information never had to travel along the graph. The soft cost used here leaves every connection available and lets learning decide which to keep, so that any modular structure is a product of training under a given cost and not of the mask; and placing inputs and outputs in different cortical systems forces information to cross the recurrent network. All costs are scaled to the same mean, so differences between them reflect which connections are cheap, not how much wiring is allowed.

### Supplementary Note 2 — The global input–output control

Placed inputs and outputs introduce a confound: because inputs were assigned by Yeo network, alignment of the network’s modules with Yeo networks could partly reflect the input layout rather than the cost. We addressed this in two ways. First, we trained three seeds per cost with global inputs and outputs, as in the original model. These networks were more accurate (0.83–0.86 versus 0.61–0.77 with placed inputs and outputs) and much less aligned with Yeo networks (NMI of the top 10% of weights 0.06–0.17 versus 0.20–0.28; all P ≤ 0.015), supporting a contribution of placement to system-level alignment. Within the global control, the SC prior still exceeded its length null in modularity (Q 0.209 versus 0.156), modularity of the Yeo partition (0.069 versus 0.038), NMI with Yeo-7 (0.193 versus 0.166) and the fraction of the strongest weights on SC edges (0.378 versus 0.250). Second, we analysed the ventral attention, limbic and default units, which have neither inputs nor outputs under placed inputs and outputs. Among these units, the SC prior produced modules better aligned with Yeo networks than the distance (NMI +0.048, 13 of 14 pairs, P = 5.9 × 10^−5^) and uniform costs (+0.035, P = 0.004), and concentrated more weight within networks than the uniform cost (1.25 versus 1.03 times chance, P = 5.8 × 10^−4^). Relative to the length null, the advantage was small with placed inputs and outputs (NMI +0.015, P = 0.077) and larger with global ones (NMI +0.062, P = 0.013). These differences, however, were smaller than the corresponding differences between the cost matrices themselves (Fig. 4d), with one exception: with global inputs and outputs, modularity of the Yeo partition differed more between networks than between cost matrices (+0.031 versus +0.021; 3 of 3 seeds, P = 0.038). The additional correspondence associated with the SC prior was largely encoded in the anatomical cost; the input layout also contributed to alignment.

### Supplementary Note 3 — Simulated resting activity

Trained networks were run without input, driven by Gaussian noise (σ = 0.5 or 1.0), and their unit activity was convolved with a canonical haemodynamic response and sampled at the fMRI repetition time. Model FC did not resemble group-average empirical FC for any cost, input–output layout or noise level (mean r between −0.011 and 0.009 per condition; |r| ≤ 0.069 for every network; Supplementary Fig. 5). Units remained active under noise (mean rate 0.14–1.52 at σ = 0.5), so the negative result does not reflect silent networks. The networks were trained only to solve tasks and never to produce spontaneous dynamics, and the directed, sign-mixed recurrent weights that solve the tasks need not generate correlations that follow the connection pattern. The resemblance between learned weights and FC (Fig. 5c) is thus a resemblance of connection patterns, largely shared through anatomy, and not of simulated dynamics. We therefore did not use simulated FC in Part II.

### Supplementary Note 4 — Training stability

Dense recurrent networks trained with Adam at a learning rate of 10^−3^ diverged in pilot runs unless gradients were clipped (norm 1.0). With clipping, all networks at λ = 3 × 10^−5^ trained stably, whereas 4 of 20 at λ = 1 × 10^−5^ (distance seed 4, SC prior seed 4, SC null seeds 3 and 4) produced non-finite losses within the first 500 steps. A weaker penalty leaves larger recurrent weights early in training, when the orthogonal initialisation combined with ReLU units can make activity grow. These runs were excluded from all analyses; cost and budget comparisons are paired within seeds, so excluding them removes the corresponding pairs. All conclusions about the budget rest on the remaining 3–5 pairs per cost (Fig. 3c) and agree in sign across costs.

### Supplementary Note 5 — Sensitivity of the generative models to the parameter grid

On the main grid (η from −16 to 0, γ from −6 to 6), the best η of the spatial + task model lay at the lower bound (−16) in 17% of participants and within one grid step of it in 31%, and |γ| was at the bound (6) in 25% and within one step of it in 39%, so the fit of the combined models could have been limited by the grid. We refitted 60 randomly chosen participants with η from −30 to 0 and γ from −12 to 12 (step 0.5), using the same targets, co-activation matrix, permutation and held-out evaluation. The spatial model was unchanged (energy 0.313 versus 0.309; best η −9, never at the bound). The combined models fitted slightly better on the wider grid (spatial + task 0.180 versus 0.194; spatial + permuted task 0.151 versus 0.162), and the principal distributional-fit versus edge-overlap pattern was maintained. Adding task co-activation to distance improved energy in 60 of 60 participants and lowered edge overlap in 60 of 60 (0.489 versus 0.553; both Wilcoxon P = 1.6 × 10^−11^). The permuted co-activation matrix fitted better than the real one in 57 of 60 (energy difference 0.028, P = 4.9 × 10^−11^), and on the wider grid the real matrix no longer had any advantage in edge overlap (real − permuted −0.010; real higher in 24 of 60, P = 0.012). The best exponents of the combined models varied widely and remained at the edge of the wider grid in 17% (real) and 2% (permuted) of participants, and within one grid step of it in 33% and 10%; with the real matrix the best γ was negative in most participants (median −9.5), meaning that edges were placed preferentially between units that were not co-active. The broad energy landscape is consistent with the affinity distribution influencing degree and clustering, without strong evidence for anatomical specificity under this optimisation objective.

## Supplementary Figures

**Supplementary Fig. 1:**
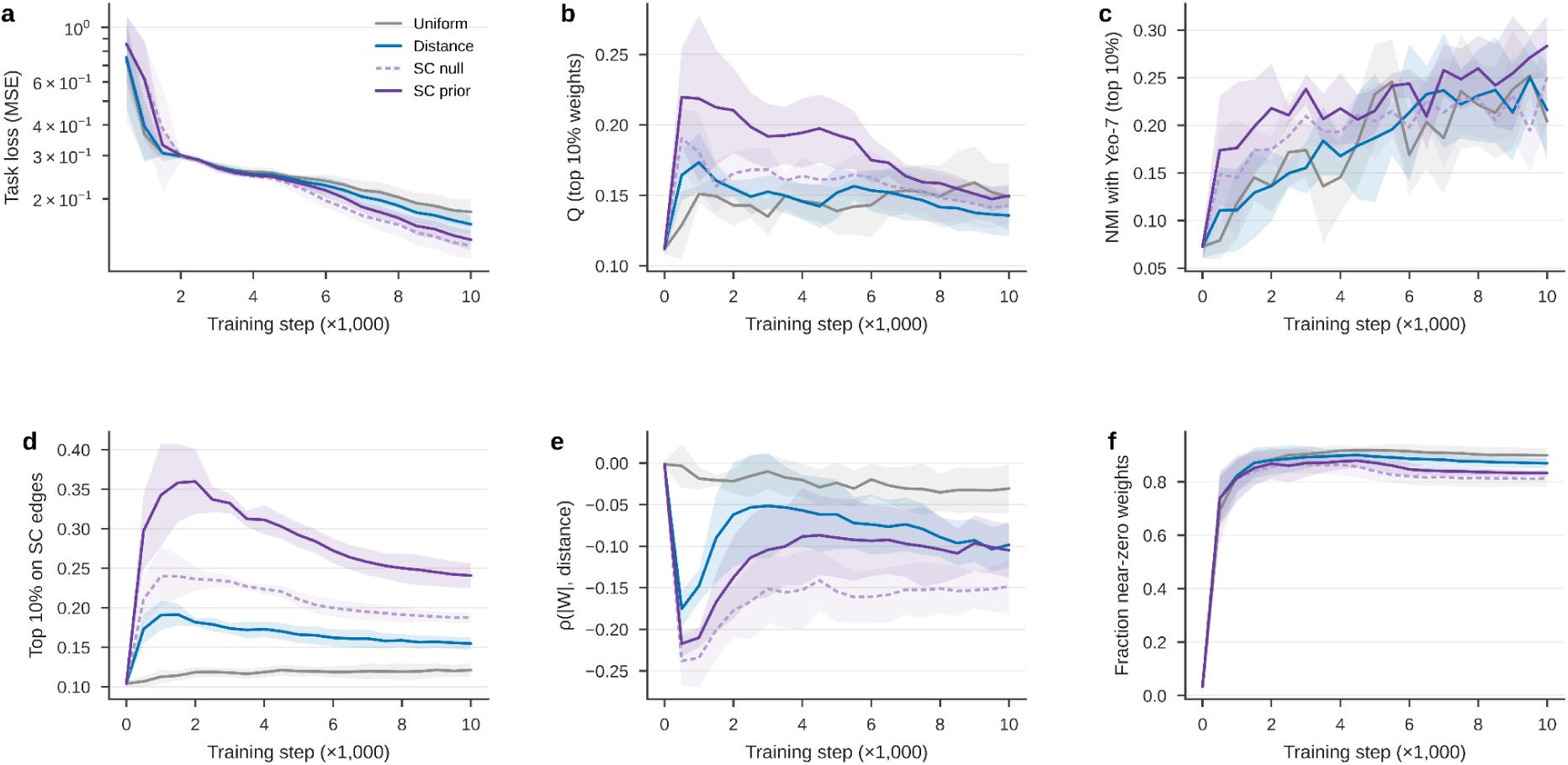
Training trajectories. Placed inputs and outputs, 20 tasks, λ = 3 × 10^−5^; mean ± s.d. over five seeds, measured every 500 steps. **a**, Task loss (log scale). **b**, Q of the strongest 10% of weights. **c**, NMI between modules of the strongest 10% of weights and Yeo-7. **d**, Fraction of the strongest 10% of weights on SC edges. **e**, Spearman correlation between |W| and distance. **f**, Fraction of weights below 1% of the maximum.

**Supplementary Fig. 2:**
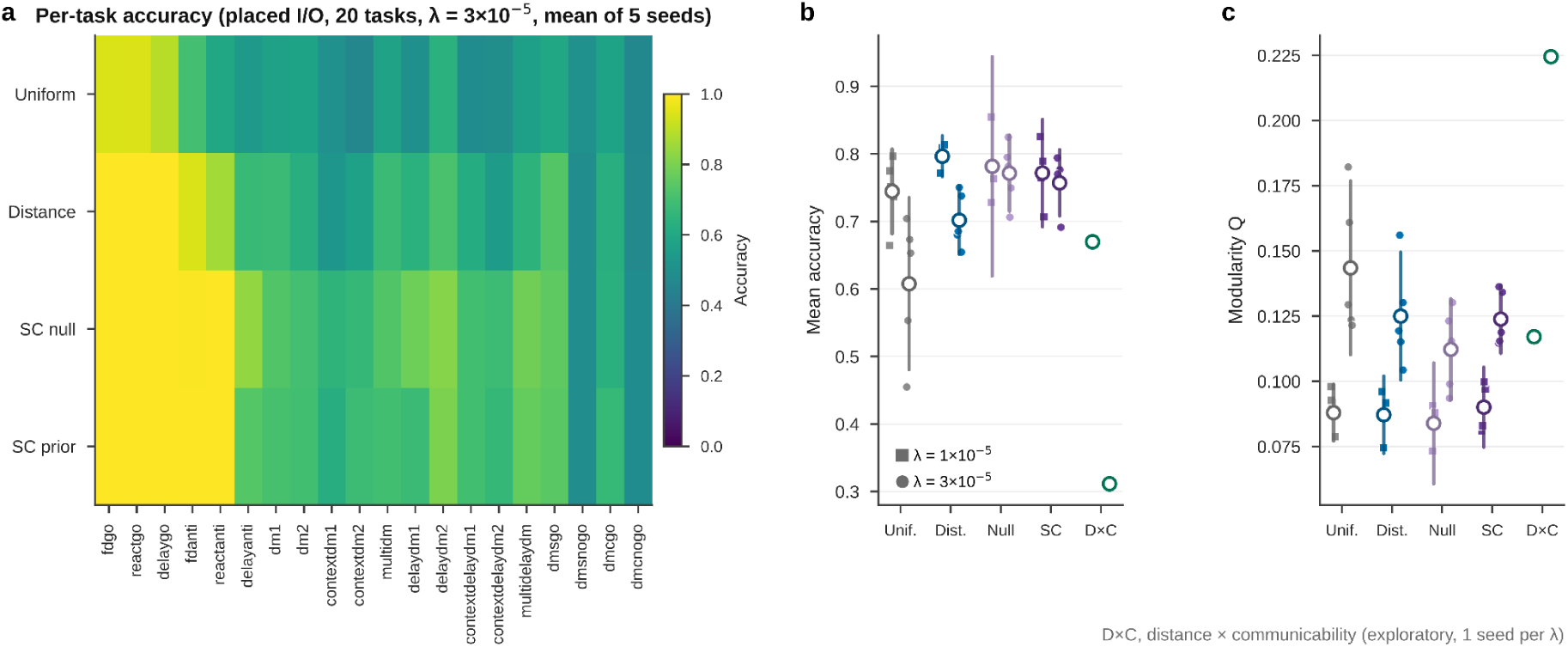
Per-task accuracy and an exploratory communicability cost. **a**, Accuracy on each of the 20 tasks (placed inputs and outputs, 20 tasks, λ = 3 × 10^−5^, mean of five seeds). **b**,**c**, Mean accuracy (**b**) and Q (**c**) for the four costs and for distance × communicability (D×C; the spatially embedded RNN of Achterberg et al.; one seed per budget) at λ = 1 × 10^−5^ (squares) and 3 × 10^−5^ (circles).

**Supplementary Fig. 3:**
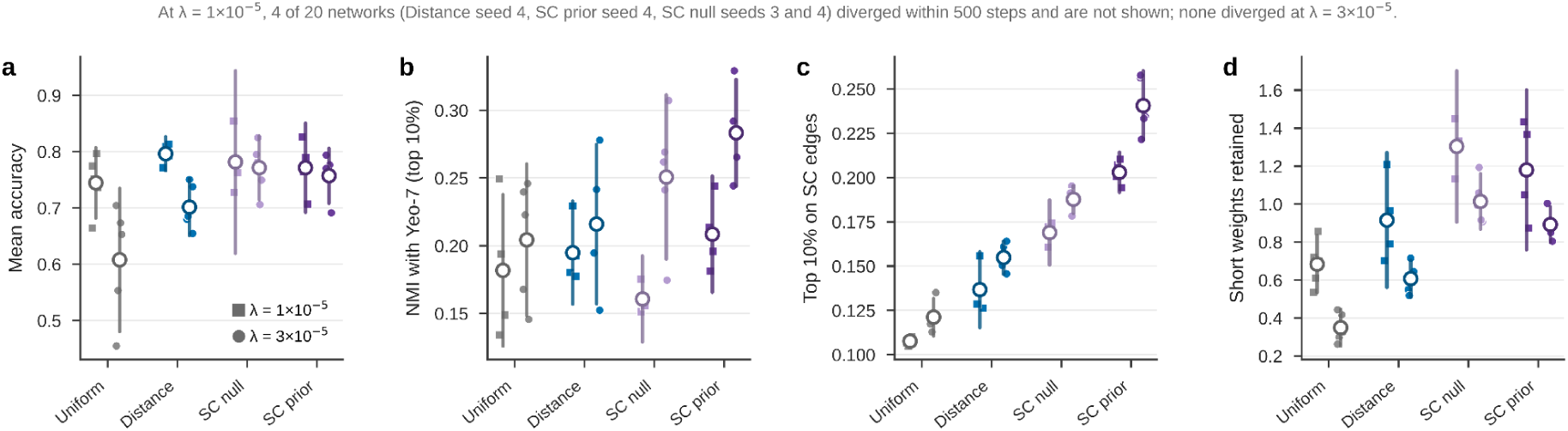
Sensitivity to the wiring budget. Placed inputs and outputs, 20 tasks. Mean accuracy (**a**), NMI with Yeo-7 (top 10% weights; **b**), fraction of the top 10% of weights on SC edges (**c**) and short-range weight retained (**d**) at λ = 1 × 10^−5^ (squares) and 3 × 10^−5^ (circles). At the weaker budget, 4 of 20 networks (distance seed 4, SC prior seed 4, SC null seeds 3 and 4) produced non-finite losses within the first 500 steps and were excluded from all analyses; none diverged at λ = 3 × 10^−5^.

**Supplementary Fig. 4:**
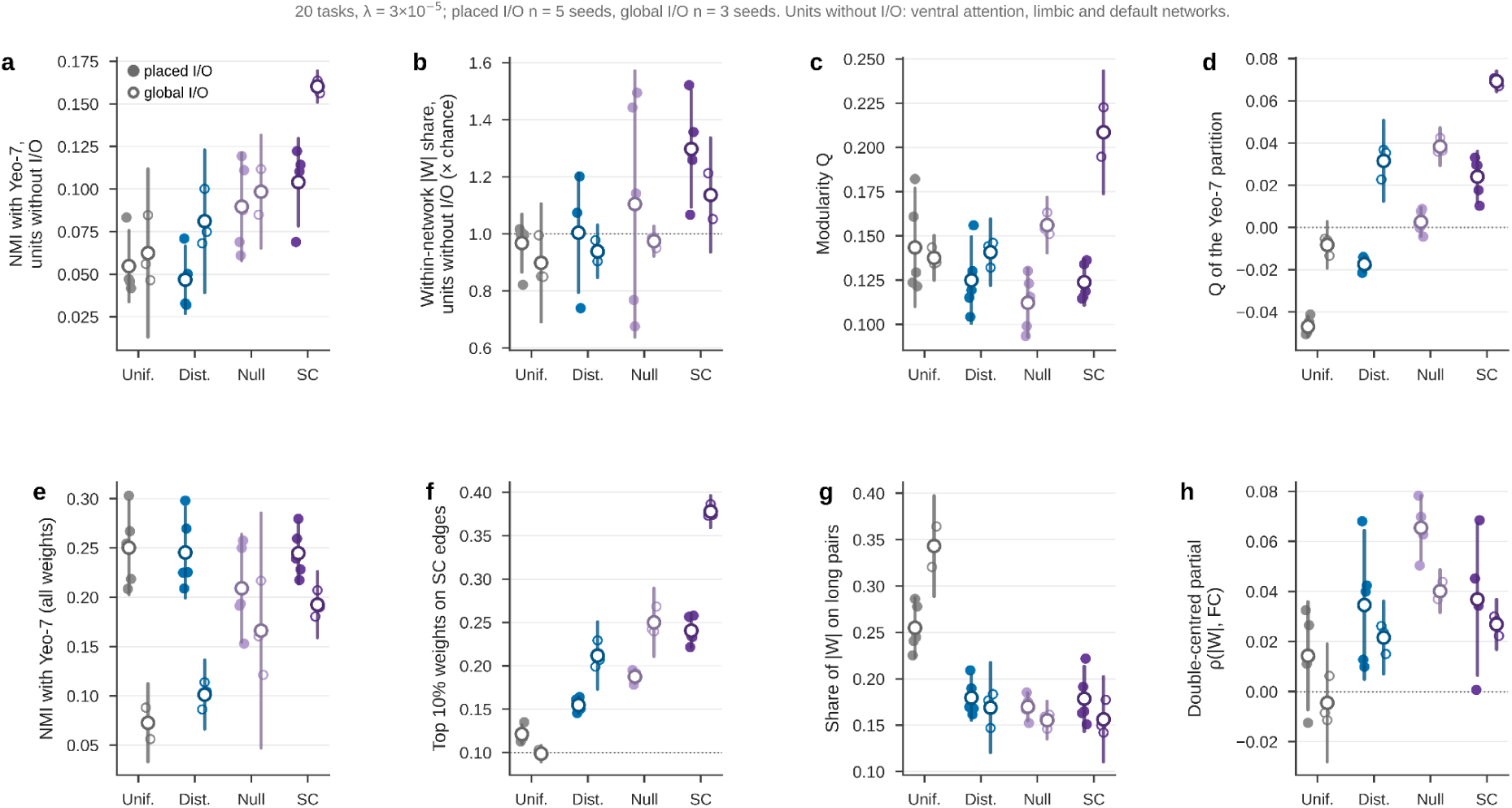
Units without inputs or outputs, and the global input–output control. 20 tasks, λ = 3 × 10^−5^; filled, placed inputs and outputs (n = 5 seeds); open, global inputs and outputs (n = 3). **a**, NMI between the modules of the ventral attention, limbic and default units (which receive no input and send no output) and their Yeo labels. **b**, Share of |W| among these units that falls within a Yeo network, relative to the share expected if weights were spread evenly over pairs (1, dotted). **c**, Q. **d**, Q of the fixed Yeo-7 partition. **e**, NMI with Yeo-7 (all weights). **f**, Fraction of the top 10% of weights on SC edges; dotted, chance. **g**, Share of |W| on long pairs. **h**, Double-centred partial correlation between |W| and group FC. Bars, mean and 95% CI.

**Supplementary Fig. 5:**
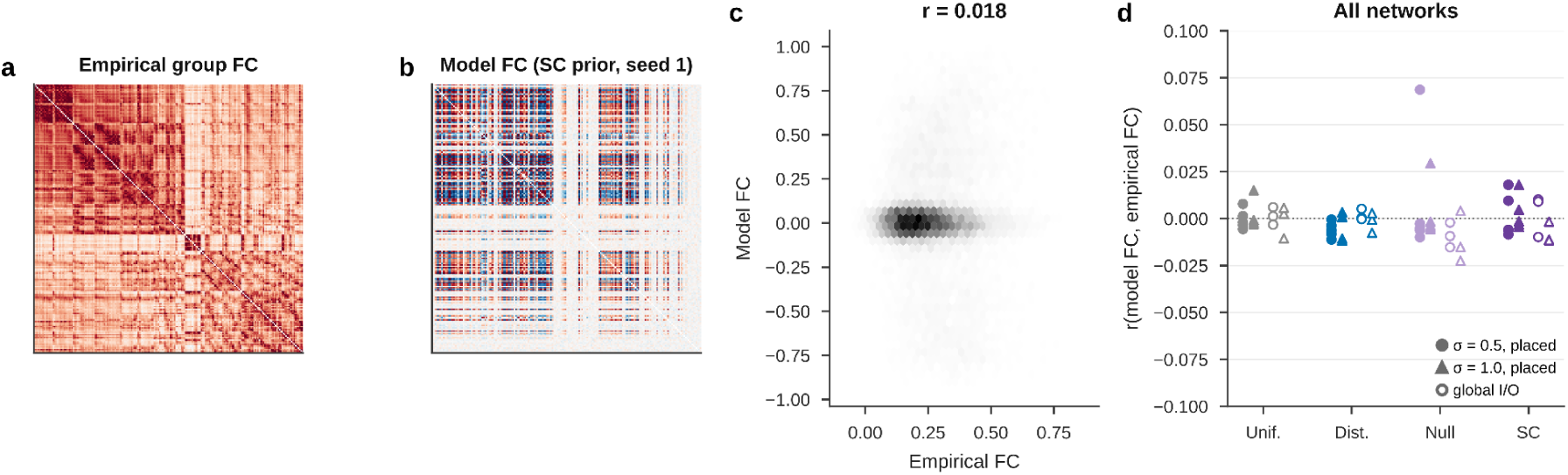
Simulated resting activity does not reproduce empirical FC. **a**, Group-average empirical FC. **b**, Model FC of one network (SC prior, seed 1) driven by noise alone (σ = 0.5) and passed through a haemodynamic response; regions ordered by Yeo network, diagonal removed. **c**, Model against empirical FC over the 19,900 region pairs. **d**, Correlation between model and empirical FC for every network (20 tasks, λ = 3 × 10^−5^) at two noise levels (circles σ = 0.5, triangles σ = 1.0); filled, placed and open, global inputs and outputs.

**Supplementary Fig. 6:**
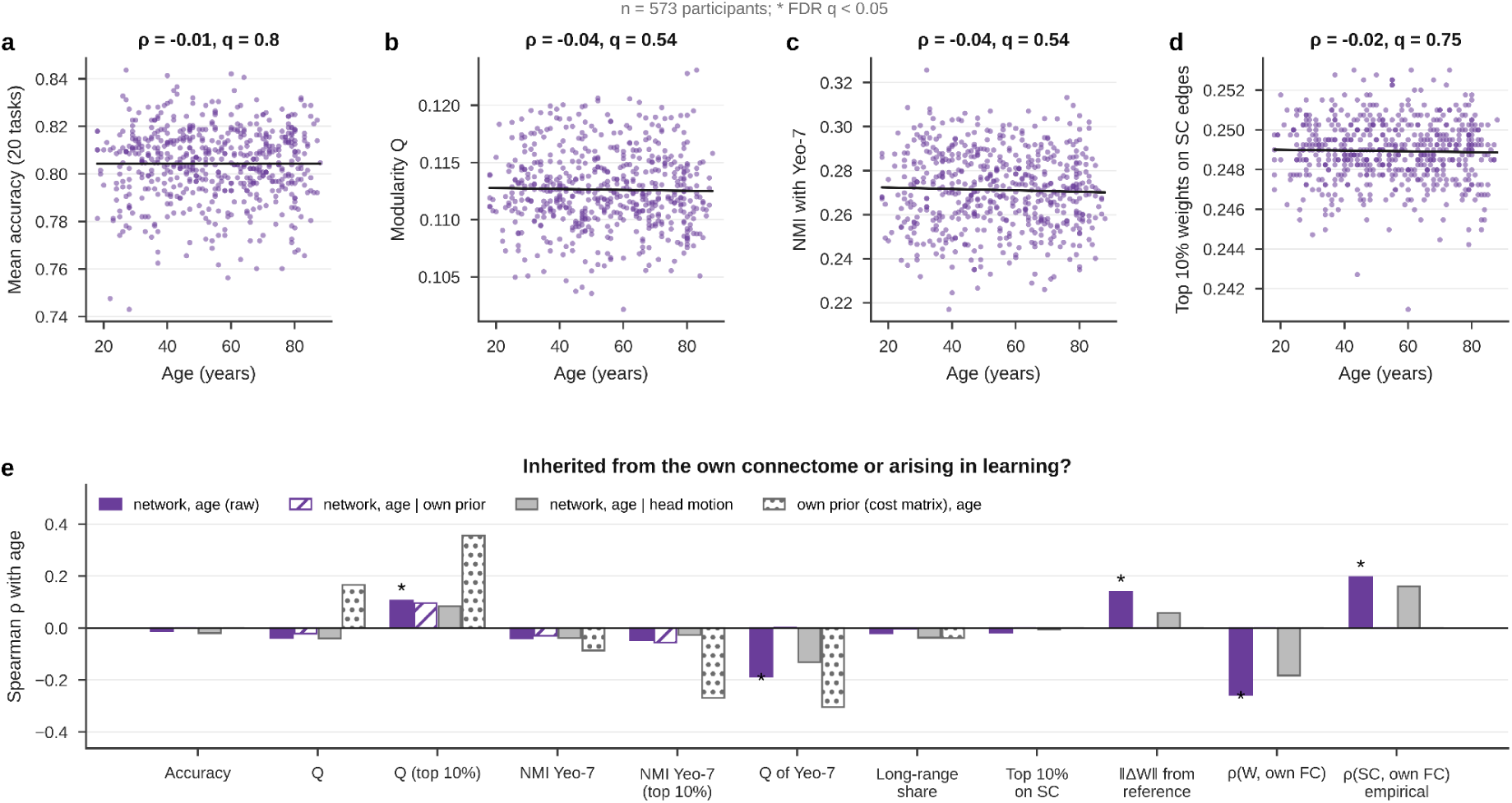
Age-related differences in individual network organisation and anatomical priors. n = 573. **a**–**d**, Mean accuracy (**a**), modularity Q (**b**), NMI between modules and Yeo-7 (**c**) and fraction of the strongest 10% of weights on group SC edges (**d**) against age; lines, least-squares fits; Spearman ρ and FDR q. **e**, Spearman correlation with age of each network measure (filled), of the same measure after controlling for the same measure computed on the participant’s own cost matrix (hatched; what learning adds beyond the cost), after controlling for head motion (grey; DVARS, n = 496), and of the measure computed on the cost matrix itself (dotted; what the network inherits). Measures without a cost-matrix equivalent have no hatched or dotted bar. ǁΔWǁ, norm of the weight change from the group reference; ρ(W, own FC), Spearman correlation between symmetrised |W| and the participant’s own FC; ρ(SC, own FC), the same for the participant’s empirical SC. *, FDR q < 0.05 for the raw correlation (13 measures).

